# An orally bioavailable monovalent DDR1 degrader disrupts collagen alignment and enhances CAR T cell activity in solid tumors

**DOI:** 10.64898/2026.11.30.770198

**Authors:** Yi Bao, Lijie Zhao, Yunliang Zhang, Fan Yang, Heng Jia, Xinyu Sun, Jing Li, Somnath Mahapatra, Rahul Mannan, Lujun Yang, Lianchao Liu, Jin Shang, Yihan Chen, Wujun Geng, Jiahui Zhu, Weixue Huang, Leyao Zeng, Stephanie J. Miner, Xuhong Cao, Jean Ching-Yi Tien, Yuanyuan Qiao, Shijun Ma, Peng Li, Qiang Yu, Zhen Wang, Arul M. Chinnaiyan, Ke Ding

**Affiliations:** Department of Urology, Peking University First Hospital; Institute of Urology, Peking University; Beijing Key Laboratory of Precision Medicine and Innovative Translation for Urogenital Diseases; National Urological Cancer Center, Beijing, 100034, China; Michigan Center for Translational Pathology, University of Michigan, Ann Arbor, MI 48109, USA; Department of Pathology, University of Michigan, Ann Arbor, MI 48109, USA; Rogel Cancer Center, University of Michigan, Ann Arbor, MI 48109, USA; State Key Laboratory of Chemical Biology, Shanghai Institute of Organic Chemistry, Chinese Academy of Sciences, Shanghai 200032, China; China–New Zealand Joint Laboratory on Biomedicine and Health, State Key Laboratory of Immune Response and Immunotherapy, Guangdong Provincial Key Laboratory of Stem Cell and Regenerative Medicine, GIBH-HKU Guangdong-Hong Kong Stem Cell and Regenerative Medicine Research Centre, GIBH-CUHK Joint Research Laboratory on Stem Cell and Regenerative Medicine, Institute of Drug Discovery, Guangzhou Institutes of Biomedicine and Health, Chinese Academy of Sciences, Guangzhou 510530, Guangdong, China; Tianfu Jincheng Laboratory, Chengdu 610212, Sichuan, China; Centre for Regenerative Medicine and Health, Hong Kong Institute of Science & Innovation, Chinese Academy of Sciences, Hong Kong Science Park, Pak Shek Kok, New Territories, Hong Kong SAR, China; Department of Surgery, Faculty of Medicine, The Chinese University of Hong Kong, Prince of Wales Hospital, Shatin, New Territories, Hong Kong SAR, China; Genome Institute of Singapore, Agency for Science, Technology and Research (A*STAR), 60 Biopolis Street, Singapore 138672; Howard Hughes Medical Institute, University of Michigan, Ann Arbor, MI 48109, USA; Department of Urology, University of Michigan, Ann Arbor, MI 48109, USA

## Abstract

Aligned collagen fibers restrict T cell access to solid tumors and limit chimeric antigen receptor (CAR) T cell therapy. Discoidin domain receptor 1 (DDR1) organizes these fibers independently of its kinase activity. Employing a HiBiT-based screen of DDR1 inhibitor analogs, we identified YLJ-4-49, an orally bioavailable monovalent degrader. YLJ-4-49 enhanced DDR1 association with the ubiquitin ligase NEDD4L and promoted NEDD4L-dependent receptor internalization and lysosomal degradation. In syngeneic tumors, YLJ-4-49 treatment shortened collagen fibers, reduced their alignment, and increased intratumoral accumulation of cytokine-producing CD8⁺ T cells. Growth suppression was attenuated in immunodeficient mice. Across xenograft models, YLJ-4-49 improved tumor control by HER2- and mesothelin-directed CAR T cells without overt toxicity. Re-expression of either wild-type or kinase-inactive DDR1 largely reversed this benefit in xenografts. These findings demonstrate that pharmacological DDR1 degradation can relieve collagen-associated immune exclusion and overcome a kinase-independent barrier to CAR T cell therapy.

## Introduction

Immunotherapies have transformed cancer treatment, yet their efficacy remains limited in many solid tumors, in part because cytotoxic T cells fail to penetrate the tumor parenchyma [1, 2]. The extracellular matrix is increasingly recognized as an active regulator of immune exclusion, with its composition, stiffness, and spatial organization shaping immune cell trafficking. In particular, highly aligned collagen fibers can form physical barriers that divert T cells away from tumor nests [3, 4]. This constraint is especially relevant to chimeric antigen receptor (CAR) T cell therapy, whose success in hematologic malignancies has not translated broadly to solid tumors, where poor infiltration through matrix-rich tissue remains a major obstacle [5, 6]. Therapeutically remodeling tumor architecture may therefore improve access for both endogenous and engineered T cells.

Discoidin domain receptor 1 (DDR1) is a collagen-binding receptor tyrosine kinase expressed predominantly in epithelial tissues [7]. Unlike many receptor tyrosine kinases, DDR1 is activated slowly and persistently following engagement by fibrillar and basement-membrane collagens [8]. Through its catalytic and scaffolding functions, DDR1 regulates cell adhesion, survival, migration, and tissue remodeling [9-11]. More recently, DDR1 has emerged as a direct organizer of tumor immune exclusion. Tumor-derived DDR1 promotes the alignment of surrounding collagen fibers, thereby restricting the penetration of antitumor T cells. Genetic ablation of DDR1 or neutralization of its extracellular domain disrupts collagen alignment, increases intratumoral T cell infiltration, and suppresses tumor growth in immunocompetent hosts. Notably, this immune-exclusion function is mediated by the extracellular domain of DDR1 and does not require its intracellular kinase domain [2]. DDR1 therefore operates not only as a signaling enzyme, but also as an extracellular architectural determinant that helps tumors establish a physical boundary against immune attack.

This noncanonical function presents a distinct therapeutic challenge. We and others have designed DDR1-targeting small molecules to inhibit receptor kinase activity, but suppression of catalytic signaling does not necessarily eliminate DDR1’s kinase-independent extracellular functions [2, 12]. Extracellular-domain-neutralizing antibodies have provided proof of principle that DDR1-mediated collagen organization is therapeutically actionable, with treatment disrupting collagen alignment and facilitating T cell infiltration [2, 13]. However, the large molecular size of antibodies can constrain their penetration into collagen-rich tumors, and their systemic administration generally requires parenteral delivery [14, 15]. More recently, heterobifunctional degraders have demonstrated the feasibility of pharmacological DDR1 depletion, including through proteasomal and autophagic pathways [16-18]. Nevertheless, their relatively large molecular size and complex physicochemical properties can compromise solubility, cellular permeability, and oral bioavailability, potentially limiting their therapeutic development [19]. Monovalent protein degraders induce target degradation through a single small-molecule scaffold without the two linked binding moieties characteristic of heterobifunctional degraders [20]. Their generally lower molecular weight can favor cellular permeability, and many avoid the high-concentration hook effect observed with heterobifunctional degraders. Well-characterized examples include the immunomodulatory drug thalidomide and the selective estrogen receptor degrader fulvestrant. Historically, the degradation activity of many such compounds emerged through phenotypic screening or mechanistic studies of known drugs. Prospectively identifying a monovalent degrader for a chosen therapeutic target remains a challenge.

A recent study showed that certain kinase inhibitors accelerate turnover by shifting kinases into states more readily cleared by endogenous degradation pathways [21]. We therefore asked whether a focused library of DDR1 inhibitor analogs could yield a monovalent DDR1 degrader. Using a HiBiT-based assay to measure cellular DDR1 abundance, we identified YLJ-4-49, an orally bioavailable small molecule that induces potent DDR1 degradation by promoting receptor internalization and endolysosomal trafficking. Mechanistically, YLJ-4-49 enhances DDR1 association with NEDD4L, an endogenous regulator of DDR1 turnover [22], and promotes NEDD4L-dependent receptor degradation. In vivo, YLJ-4-49 disrupts aligned collagen architecture, increases intratumoral accumulation of functional CD8⁺ T cells, and markedly suppresses tumor growth in immunocompetent, but not immunodeficient, hosts. Moreover, YLJ-4-49 enhances the antitumor efficacy of HER2- and mesothelin-directed CAR T cells in solid tumor models. Restoration of either wild-type or kinase-inactive DDR1 attenuates this therapeutic benefit, supporting a kinase-independent role for DDR1 in resistance to CAR T cell therapy. Together, these findings establish pharmacological induction of NEDD4L-dependent DDR1 turnover as a strategy to overcome collagen-associated immune exclusion and enhance antitumor immunity mediated by both endogenous and engineered T cells. More broadly, this work provides a potentially generalizable framework for the prospective discovery of monovalent degraders targeting various oncoproteins.

## Results

### YLJ-4-49 induces post-transcriptional degradation of DDR1

Previous studies have implicated DDR1 in promoting tumor immune exclusion in breast cancer [2]. To determine whether this function extends to other malignancies, we analyzed human tumor datasets and found that *DDR1* expression was inversely correlated with the expression of cytotoxic T cell-associated genes, including *CD8A*, *IFNG*, and *GZMB*, across diverse cancer types, including pancreatic, lung, melanoma, metastatic prostate, and colorectal cancers (**Fig. S1A**). These findings suggest that DDR1-mediated immune exclusion may represent a broadly conserved mechanism across multiple malignancies. To investigate this possibility experimentally, we examined the immune dependence of DDR1-mediated tumor growth using the syngeneic TRAMP-C2 prostate cancer model. Genetic depletion of *Ddr1* using two independent single-guide RNAs (sgRNAs) nearly abolished tumor growth in the immunocompetent syngeneic mice, whereas neither sgRNA significantly affected tumor growth in severe combined immunodeficient (SCID) mice (**Fig. 1A**). Consistent with previous findings in breast cancer, these results support a broader role for DDR1 in tumor immune exclusion and demonstrate that the antitumor effects of DDR1 depletion are strongly dependent on host immune competence, providing a rationale for therapeutic strategies aimed at pharmacologically eliminating DDR1.

**Figure 1.**
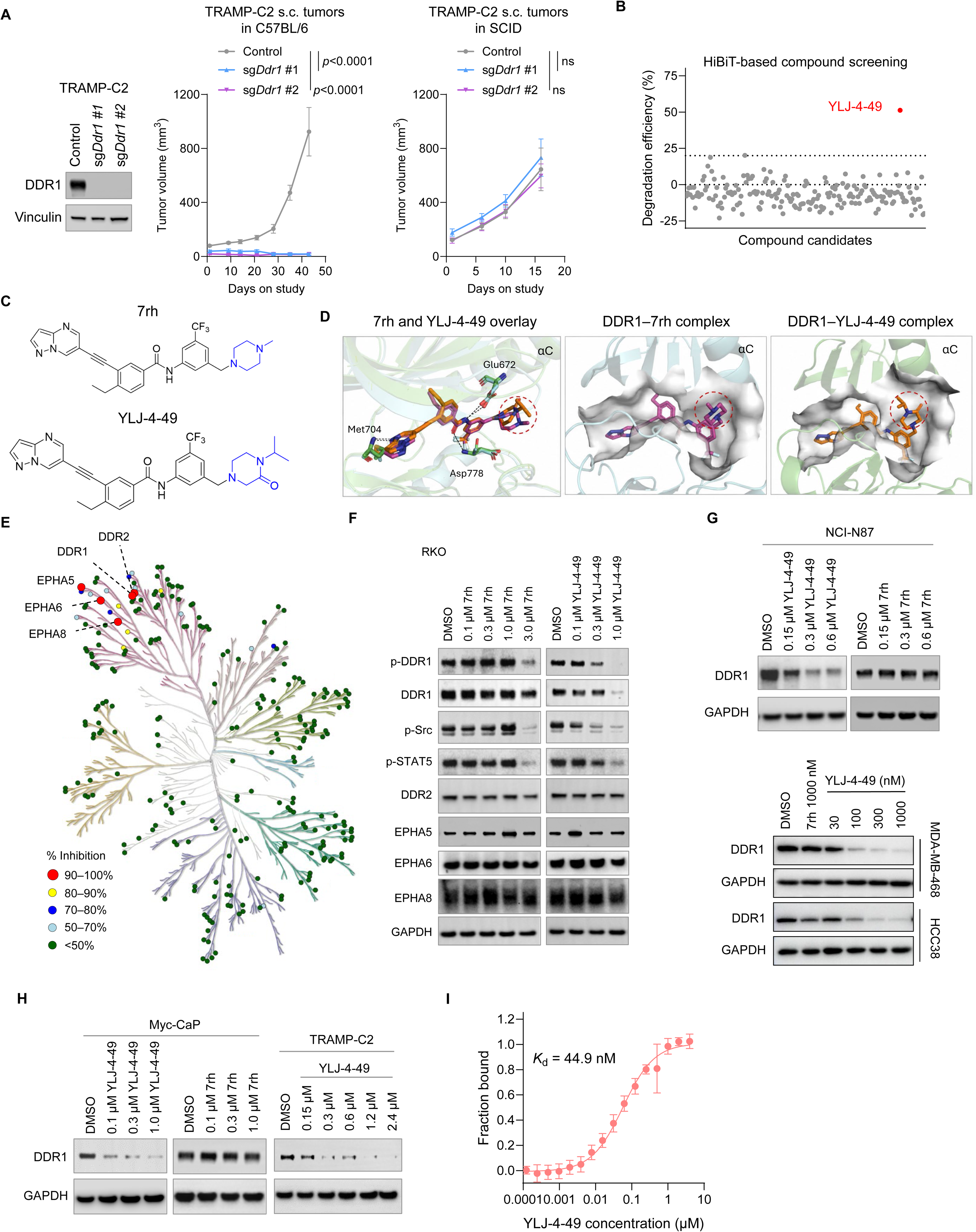
Identification and characterization of the monovalent DDR1 degrader YLJ-4-49. **(A)** Immunoblot validation of *Ddr1* depletion using two independent sgRNAs in TRAMP-C2 cells (left) and growth of the resulting subcutaneous tumors in immunocompetent C57BL/6 (middle) or immunodeficient SCID mice (right). *n* = 5–6 mice per group. ns, not significant. Data are presented as mean ± SEM. Statistical significance was determined using two-way ANOVA with Bonferroni’s correction for multiple comparisons. **(B)** HiBiT-based compound screening in A549 human lung cancer cells, showing DDR1 degradation efficiency, with YLJ-4-49 highlighted. **(C)** Chemical structures of 7rh and YLJ-4-49, with the distinct moieties highlighted in blue. **(D)** Structural comparison of 7rh and YLJ-4-49 bound to DDR1. Left: Superposition of the binding modes of 7rh and YLJ-4-49 in the ATP-binding pocket of DDR1. The DDR1–7rh and DDR1–YLJ-4-49 complexes are shown as cyan and green cartoons, respectively. Key interacting residues are shown as sticks, and hydrogen bonds are indicated by black dashed lines. 7rh and YLJ-4-49 are shown as purple and orange sticks, respectively. Middle and right: Surface representations of the DDR1 binding pockets with bound 7rh (middle) and YLJ-4-49 (right), respectively. The regions containing the different terminal substituents are highlighted by a red dashed circle. **(E)** Kinome profiling of YLJ-4-49 for 340 kinases; colors indicate the percentage-inhibition categories defined in the panel. Data were acquired from independent duplicates. **(F)** Immunoblot analysis of the indicated proteins in RKO cells treated with DMSO, 7rh, or YLJ-4-49 at the indicated concentrations. **(G, H)** Immunoblot analysis of DDR1 in NCI-N87 cells, MDA-MB-468 and HCC38 cells (G), and Myc-CaP and TRAMP-C2 cells (H) after the indicated treatments. **(I)** Concentration-dependent binding of YLJ-4-49 to the DDR1 kinase domain in SpS binding assay. Data were acquired from three biological replicates. Data are presented as mean ± SD.

To prospectively identify monovalent DDR1 degraders, we adopted a target-directed strategy that coupled a focused inhibitor analog library with HiBiT-based screening of cellular DDR1 protein abundance. We reasoned that an established DDR1-binding scaffold could provide a chemical starting point for identifying compounds that promote receptor depletion. We therefore screened a library of 188 analogs of 7rh, a DDR1 kinase inhibitor previously reported by our group [12], using A549 cells in which the endogenous DDR1 gene was tagged with HiBiT. This screen identified YLJ-4-49 (**Fig. S1B**) as a potent inducer of DDR1 protein depletion (**Fig. 1B**). YLJ-4-49 shared the core scaffold of 7rh but differed in its terminal substituents (**Fig. 1C**).

To determine whether YLJ-4-49 retained the DDR1-binding mode of the inhibitor scaffold, we determined the crystal structures of the DDR1 kinase domain in complex with 7rh and YLJ-4-49. The two complexes exhibited similar overall kinase domain conformations (**Fig. S1C**), and the binding poses of both ligands were well supported by their corresponding electron density maps (**Fig. S1D**). Structural superposition revealed that 7rh and YLJ-4-49 adopted nearly identical binding orientations within the ATP-binding pocket of DDR1, with their core scaffolds closely overlapping (**Fig. 1D**). Both compounds formed conserved hydrogen-bonding interactions with Met704 in the hinge region, Glu672 in the αC-helix, and Asp778 in the DFG motif. Their structural differences were primarily confined to the terminal substituents, which extended toward a solvent-exposed region adjacent to the αC-helix, as illustrated by surface representations of the two complexes (**Fig. 1D**). These structures indicate that YLJ-4-49 preserves the principal DDR1-binding interactions of 7rh despite differences in its solvent-exposed terminal substituents.

Consistent with the reported selectivity profile of 7rh [12], kinome profiling identified DDR1 as a major target of YLJ-4-49, with additional inhibitory activity against DDR2 and several members of the EphA receptor tyrosine kinase family, including EPHA5, EPHA6, and EPHA8 (**Fig. 1E**). Despite their conserved DDR1-binding interactions, 7rh and YLJ-4-49 differed markedly in their effects on receptor abundance. Immunoblot analysis in human colorectal carcinoma RKO cells showed that 7rh suppressed DDR1 phosphorylation and downstream signaling, as evidenced by reduced phosphorylation of Src and STAT5, but had little effect on total DDR1 protein abundance (**Fig. 1F**). In contrast, YLJ-4-49 induced a pronounced, concentration-dependent reduction in both phosphorylated and total DDR1 protein levels (**Fig. 1F**). This comparison validated the DDR1-depleting activity detected by the HiBiT screen and distinguished YLJ-4-49 from the parent kinase inhibitor. Despite its inhibitory activity against DDR2 and the EphA kinases, YLJ-4-49 did not induce comparable depletion of these proteins, indicating preferential depletion of DDR1 under the tested conditions (**Fig. 1F**).

Immunoblot analyses further demonstrated concentration-dependent DDR1 depletion by YLJ-4-49 across a broad panel of human cancer cell lines, including triple-negative breast cancer (MDA-MB-468 and HCC38), gastric cancer (NCI-N87), lung adenocarcinoma (NCI-H23), and pancreatic ductal adenocarcinoma (T3M-4), as well as murine prostate cancer cell lines, Myc-CaP and TRAMP-C2 (**Fig. 1G–H** and **Fig. S2A**). Time-course analyses revealed that DDR1 depletion was detectable as early as 6 hours after treatment and became more pronounced at 12 and 24 hours (**Fig. S2B**). Cellular thermal shift assays in Myc-CaP cells demonstrated increased thermal stability of DDR1 following YLJ-4-49 treatment, supporting cellular target engagement (**Fig. S2C**). Consistently, an independent binding assay revealed high-affinity binding, with an apparent dissociation constant (*K*d) of 44.9 nM (**Fig. 1I**). Furthermore, cycloheximide-chase experiments in MDA-MB-468 cells showed that YLJ-4-49 accelerated DDR1 protein turnover (**Fig. S2D**), whereas DDR1 mRNA levels were unchanged under the tested conditions (**Fig. S2E**). Collectively, these findings establish YLJ-4-49 as a DDR1-targeting small molecule that promotes robust, post-transcriptional receptor degradation across diverse cancer models. Its identification demonstrates the feasibility of discovering a monovalent degrader of a predefined kinase target by coupling an inhibitor analog library with HiBiT-based screening for target protein depletion.

### YLJ-4-49 promotes DDR1 internalization and endolysosomal degradation

We next investigated the pathway responsible for YLJ-4-49-induced DDR1 degradation. Bafilomycin A1 and chloroquine, which impair lysosomal acidification and function [23, 24], and apilimod, a selective inhibitor of PIKfyve-dependent lysosomal degradation [25, 26], each attenuated YLJ-4-49-induced DDR1 depletion in human NCI-H23 and murine TRAMP-C2 cancer cells (**Fig. 2A**, left, and **Fig. 2B**). These findings were further validated in additional cancer models (**Fig. 2A**, right, and **Fig. S3A**), supporting a lysosome-dependent mechanism of DDR1 degradation. By contrast, the proteasome inhibitors bortezomib and carfilzomib failed to prevent YLJ-4-49-induced DDR1 depletion (**Fig. 2A**, left), indicating that this process is independent of proteasomal degradation. Furthermore, immunofluorescence imaging revealed that DDR1 was predominantly localized to the plasma membrane under basal conditions, whereas YLJ-4-49 treatment induced its redistribution from the cell periphery into intracellular puncta, followed by a progressive reduction in DDR1 signal at 8 and 16 hours (**Fig. 2C**). This temporal pattern is consistent with the sequential process of plasma membrane protein internalization and subsequent lysosomal degradation [27, 28]. To delineate the intracellular trafficking route, we performed immunofluorescence co-staining with endosomal and lysosomal markers. DDR1-positive puncta exhibited sequential colocalization with the early endosomal marker EEA1 [29] at 0.5 hours, the late endosomal marker Rab7 [30] at 1.5 hours, and the lysosomal marker LAMP1 [31] at 4 hours following YLJ-4-49 treatment (**Fig. 2D**). This temporal progression, together with the inhibitor-rescue experiments, supports the trafficking of internalized DDR1 through the endolysosomal pathway for subsequent lysosomal degradation [28]. To determine whether canonical autophagy contributes to this process, we disrupted ATG7, an essential regulator of autophagosome formation [32]. Notably, ATG7 depletion failed to prevent YLJ-4-49-induced DDR1 degradation (**Fig. S3B**), indicating that ATG7-dependent autophagy is dispensable. Collectively, these findings support a mechanism whereby YLJ-4-49 promotes DDR1 internalization and trafficking through the endosome-lysosome pathway, rather than canonical autophagosome-mediated degradation.

**Figure 2.**
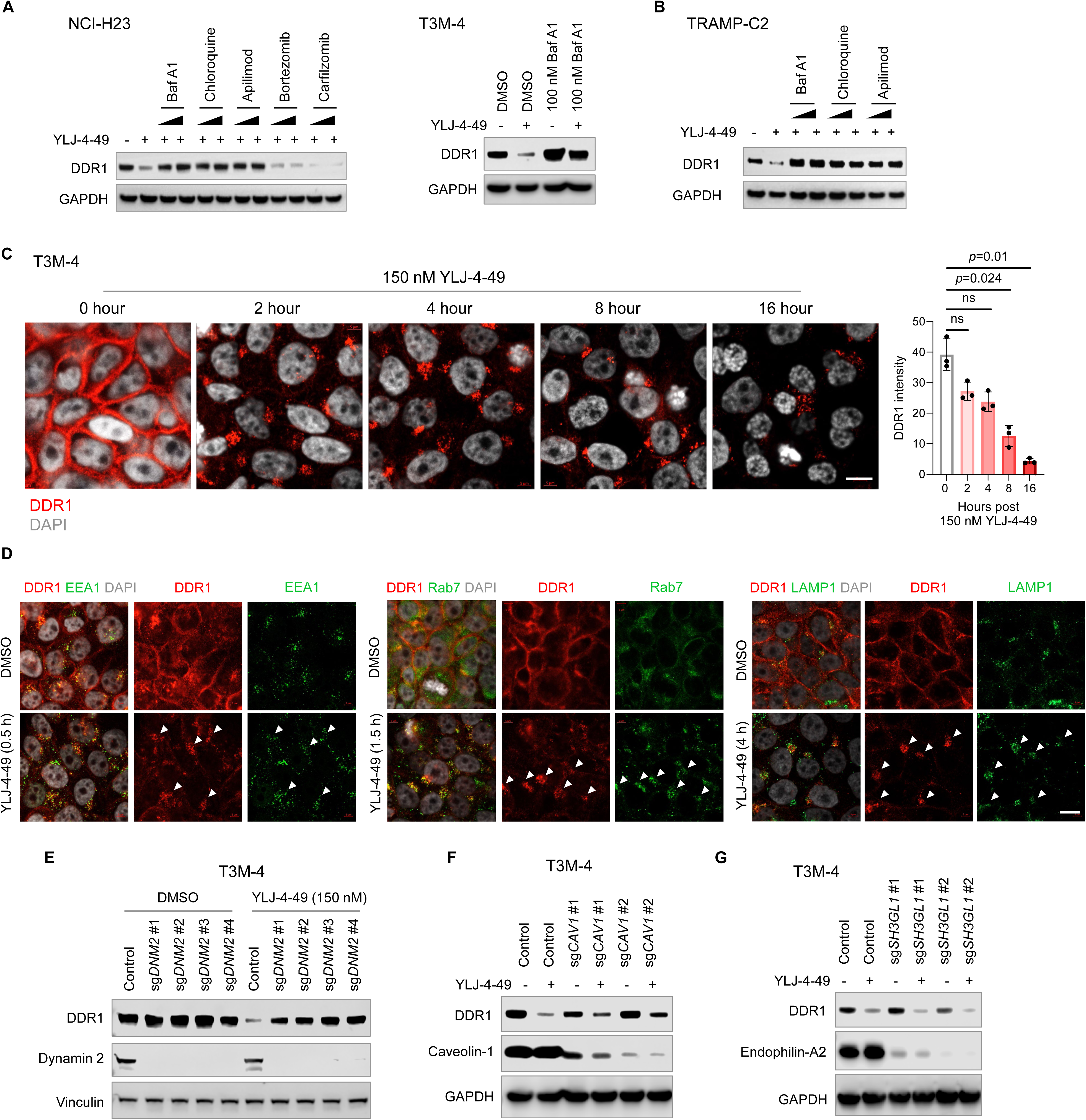
YLJ-4-49 promotes DDR1 internalization and endolysosomal degradation involving dynamin 2 and caveolin-1. **(A)** Left: Immunoblot analysis of DDR1 in NCI-H23 cells treated with 150 nM YLJ-4-49 in the presence or absence of bafilomycin A1 (Baf A1; 100 or 200 nM), chloroquine (15 or 30 µM), apilimod (150 or 300 nM), bortezomib (50 or 100 nM), or carfilzomib (50 or 100 nM). Right: Immunoblot analysis of DDR1 in T3M-4 cells treated with 150 nM YLJ-4-49 in the presence or absence of 100 nM bafilomycin A1. **(B)** Immunoblot analysis of DDR1 in TRAMP-C2 cells treated with 150 nM YLJ-4-49 with or without bafilomycin A1 (Baf A1; 100 or 200 nM), chloroquine (15 or 30 µM), or apilimod (150 or 300 nM). In (A) and (B), cells were pretreated with the indicated autophagy or proteasome inhibitors for 3 hours, followed by the addition of YLJ-4-49 for an additional 16 hours. **(C)** Representative DDR1 immunofluorescence images of T3M-4 cells before and 2, 4, 8, and 16 hours after treatment with 150 nM YLJ-4-49, with quantification of relative DDR1 signal. DDR1 is shown in red and DAPI in gray. Scale bar, 10 µm. Data are presented as mean ± SD. Statistical significance was determined using unpaired Student’s t-tests with Bonferroni’s correction for multiple comparisons. ns, not significant. **(D)** Representative co-staining of DDR1 with EEA1, Rab7, or LAMP1 after 0.5, 1.5, or 4 hours of 150 nM YLJ-4-49 treatment, respectively, compared with DMSO controls in T3M-4 cells. Arrowheads mark examples of overlapping DDR1 and compartment-marker signals. Scale bar, 10 µm. **(E)** Immunoblot analysis of DDR1 and dynamin 2 in control T3M-4 cells or cells expressing one of four *DNM2*-targeting sgRNAs after DMSO or 150 nM YLJ-4-49 treatment. **(F,G)** Immunoblot analysis of DDR1 after treatment of control T3M-4 cells or cells expressing two independent sgRNAs targeting *CAV1* (F) or *SH3GL1* (G). Caveolin-1 and endophilin A2 blots show depletion of the respective proteins.

To identify the endocytic machinery required for YLJ-4-49-induced DDR1 degradation, we systematically disrupted candidate endocytosis-associated genes. Depletion of *DNM2*, which encodes dynamin 2, markedly attenuated YLJ-4-49-induced DDR1 degradation (**Fig. 2E**). Dynamin 2 is a large GTPase that mediates membrane scission during endocytic vesicle formation, facilitating the internalization of cell-surface cargo [33]. Given that dynamin 2 participates in multiple endocytic pathways, including clathrin-mediated, caveolae-associated, and endophilin-mediated endocytosis [33, 34], we next sought to delineate the pathway involved in DDR1 degradation by YLJ-4-49. To this end, we individually disrupted key endocytic regulators, including caveolin-1 (*CAV1*), endophilin A2 (*SH3GL1*), clathrin heavy chain (*CLTC*), and adaptor protein complex 2 subunit alpha 1 (*AP2A1*). Notably, depletion of *CAV1* (**Fig. 2F**), but not *SH3GL1*, *CLTC*, or *AP2A1*, attenuated YLJ-4-49-induced DDR1 degradation (**Fig. 2G** and **Fig. S3C–S3D**). Furthermore, two independent sgRNAs targeting *CAV1* exhibited differential depletion efficiencies, with the more effective sgRNA (#2) conferring a greater rescue of DDR1 protein levels following YLJ-4-49 treatment (**Fig. 2F**). This correlation between CAV1 depletion efficiency and the extent of DDR1 rescue further supports a functional requirement for caveolin-1 in this process. Collectively, these findings implicate a dynamin 2- and caveolin-1-dependent endocytic mechanism in YLJ-4-49-induced DDR1 degradation, supporting the involvement of caveolae-associated trafficking in DDR1 delivery to the lysosomal compartment.

### NEDD4L mediates YLJ-4-49-induced DDR1 internalization and degradation

To identify molecular mediators linking YLJ-4-49 treatment to DDR1 turnover, we compared DDR1-associated protein complexes following treatment with YLJ-4-49 or vehicle. Proteomic analysis revealed that YLJ-4-49 markedly enhanced the association of several proteins with DDR1 (**Fig. 3A**). Among these, NEDD4L, an E3 ubiquitin ligase previously implicated in regulating basal DDR1 turnover [22], emerged as a candidate mediator of YLJ-4-49-induced DDR1 degradation. Co-immunoprecipitation assays in NCI-H23 cells further confirmed that YLJ-4-49 promoted the interaction between DDR1 and NEDD4L (**Fig. 3B**). To determine the functional requirement for NEDD4L, we depleted NEDD4L using either CRISPR-Cas9-mediated gene disruption (**Fig. 3C-D**) or siRNA-mediated knockdown (**Fig. 3E**). Notably, NEDD4L depletion markedly attenuated YLJ-4-49-induced DDR1 degradation across multiple cancer cell models (**Fig. 3C–E**). Immunofluorescence analysis further revealed that whereas YLJ-4-49 induced the redistribution of DDR1 from the plasma membrane into intracellular puncta, NEDD4L-depleted cells retained prominent peripheral DDR1 staining following YLJ-4-49 treatment (**Fig. 3F**). Collectively, these findings identify NEDD4L as a critical mediator of YLJ-4-49-induced DDR1 internalization and subsequent lysosomal degradation.

**Figure 3.**
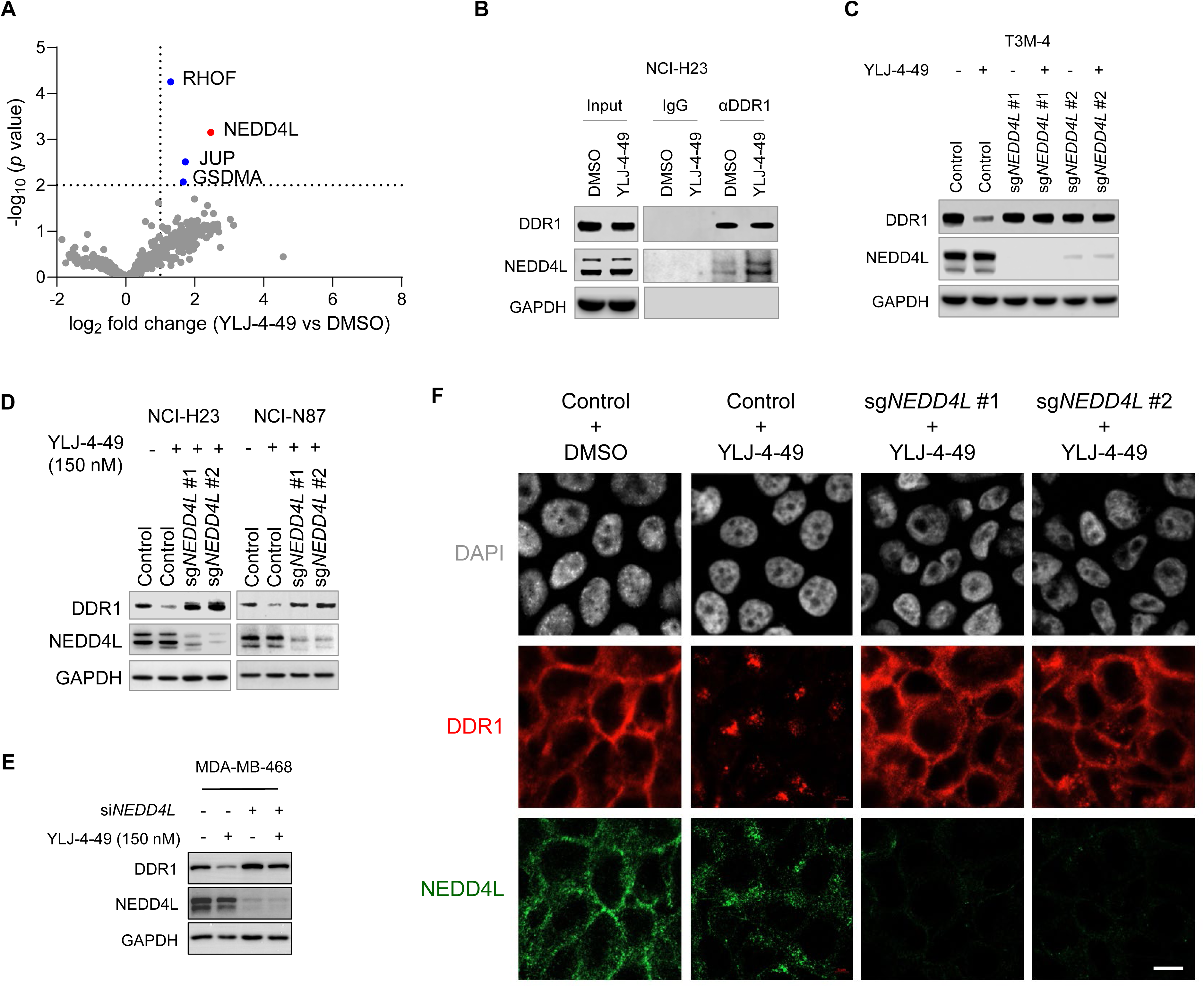
NEDD4L mediates YLJ-4-49-induced DDR1 internalization and degradation. **(A)** Comparative mass spectrometry-based proteomic analysis of DDR1-associated proteins in MDA-MB-231 cells stably overexpressing DDR1-GFP following treatment with 150 nM YLJ-4-49 or DMSO in the presence of 0.2 μM bafilomycin A1. Volcano plot showing proteins enriched in Anti-GFP mAb immunoprecipitates relative to DMSO controls. Data were obtained from three biological replicates. NEDD4L, a previously reported regulator of DDR1 turnover, is highlighted in red. **(B)** Co-immunoprecipitation analysis of DDR1-associated NEDD4L in NCI-H23 cells treated with DMSO or 150 nM YLJ-4-49 for two hours. Input, IgG control, and DDR1 immunoprecipitates are shown. **(C)** Immunoblot analysis of NEDD4L and DDR1 in control T3M-4 cells or cells expressing two independent NEDD4L-targeting sgRNAs, with or without 150 nM YLJ-4-49 for 16 hours. **(D)** Immunoblot analysis in NCI-H23 and NCI-N87 cells after *NEDD4L* depletion and treatment with 150 nM YLJ-4-49 for 16 hours. **(E)** Immunoblot analysis of MDA-MB-468 cells after siRNA-mediated NEDD4L depletion and treatment with 150 nM YLJ-4-49 for 16 hours. **(F)** Representative immunofluorescence images showing DDR1 localization in control or *NEDD4L*-depleted cells with 150 nM YLJ-4-49 treatment for four hours in T3M-4 cells. DDR1 is red, NEDD4L is green, and DAPI is gray. Scale bar, 10 µm.

### Pharmacological DDR1 degradation remodels collagen architecture and enhances antitumor immunity

We next investigated whether pharmacological DDR1 depletion could recapitulate the immune-dependent antitumor effects of genetic *Ddr1* ablation. Intraperitoneal administration of YLJ-4-49 markedly suppressed TRAMP-C2 tumor growth in immunocompetent syngeneic mice, whereas its antitumor activity was attenuated and did not reach statistical significance in severely immunodeficient NOD.Cg-*Prkdc*^scid^ *Il2rg*^tm1Wjl^/SzJ (NSG) mice (**Fig. 4A**). Immunoblot analysis of excised tumors confirmed substantial DDR1 protein depletion following YLJ-4-49 treatment (**Fig. 4B**). These findings demonstrate effective DDR1 depletion in vivo and suggest a substantial contribution of host immunity to the antitumor activity of YLJ-4-49. Importantly, YLJ-4-49 treatment was well tolerated under the dosing regimen tested, with no appreciable body-weight loss in either host background (**Fig. 4A**), no significant alterations in the measured serum chemistry parameters (**Fig. 4C**), and no overt histopathological abnormalities in the liver, kidney, or spleen (**Fig. 4D**).

**Figure 4.**
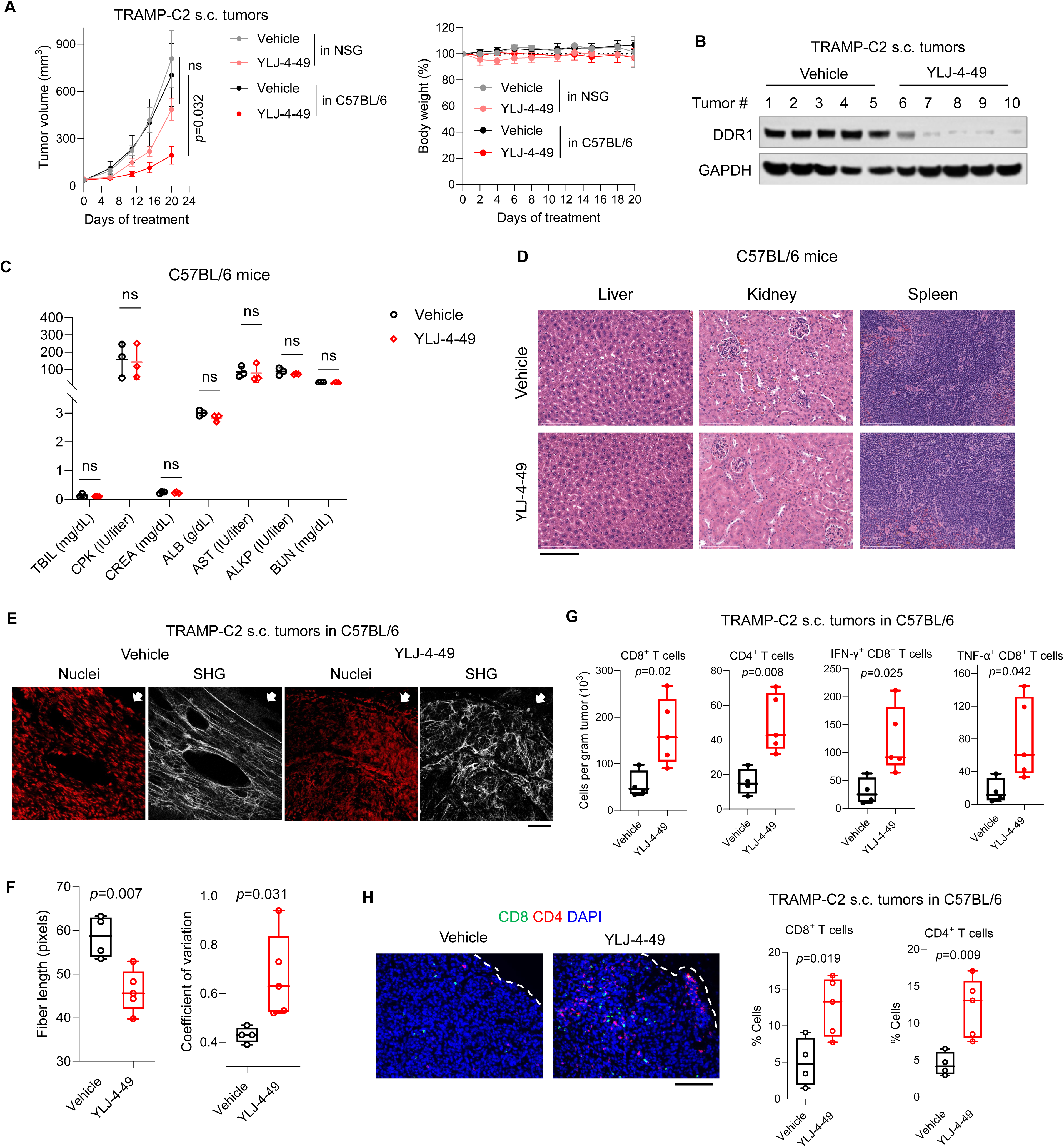
Pharmacological DDR1 depletion alters collagen architecture and increases intratumoral T cell abundance. **(A)** Tumor growth and relative body weight in C57BL/6 and NSG mice bearing subcutaneous TRAMP-C2 tumors and treated with vehicle or YLJ-4-49 (20 mg/kg, intraperitoneally, every other day). *n* = 5–7 mice per group. Data are presented as mean ± SEM. **(B)** Immunoblot analysis of DDR1 in excised TRAMP-C2 tumors from mice treated in (A). **(C)** Serum chemistry in mice treated in (A), including total bilirubin (TBIL), creatine phosphokinase (CPK), creatinine (CREA), albumin (ALB), aspartate aminotransferase (AST), alkaline phosphatase (ALKP), and blood urea nitrogen (BUN). Data are presented as mean ± SD. **(D)** Representative histological sections of liver, kidney, and spleen from mice treated in (A). Scale bar, 125 μm. **(E)** Representative second-harmonic generation (SHG) images of collagen fibers in TRAMP-C2 tumors from C57BL/6 mice, with corresponding nuclear staining shown alongside. Arrows indicate tumor margins. Scale bar, 20 μm. **(F)** Quantification of collagen fiber length, expressed in pixels, and the reported coefficient of variation from the collagen-image analysis in (E). **(G)** Flow cytometric quantification of intratumoral CD8⁺ and CD4⁺ T cells and IFN-γ⁺ or TNF-α⁺ CD8⁺ T cells, expressed as cells per gram of tumor (×10³). **(H)** Representative tumor immunofluorescence images (left) and quantification (right) of CD8⁺ and CD4⁺ cells. CD8 is green, CD4 is red, and DAPI is blue. Dashed lines delineate the tissue boundary shown. Scale bar, 100 μm. *n* = 4–5 mice per group in (F–H). Data are presented as box-and-whisker plots in (F–H). Statistical significance was determined using two-way ANOVA in (A) and unpaired Student’s t-tests in (C) and (F–H) with Bonferroni’s correction for multiple comparisons. ns, not significant.

Previous studies have demonstrated that DDR1 promotes tumor immune exclusion by organizing collagen fibers into highly aligned structures that restrict T cell infiltration [2]. We therefore investigated whether YLJ-4-49-mediated DDR1 depletion could similarly alter collagen architecture within the tumor microenvironment. Second-harmonic generation (SHG) imaging revealed long, highly aligned collagen fibers in vehicle-treated TRAMP-C2 tumors, whereas YLJ-4-49-treated tumors exhibited a more disorganized collagen architecture (**Fig. 4E**). Quantitative analysis further demonstrated an increased coefficient of variation of collagen fiber orientation angles, indicative of greater angular dispersion and reduced fiber alignment, together with a significant reduction in collagen fiber length following treatment (**Fig. 4F**). Given the established role of aligned collagen fibers in restricting immune cell infiltration, we next examined whether these structural alterations were accompanied by increased intratumoral T cell accumulation. Flow cytometric analysis revealed increased numbers of intratumoral CD8⁺ and CD4⁺ T cells, accompanied by increased numbers of IFN-γ⁺ and TNF-α⁺ CD8⁺ T cells following YLJ-4-49 treatment (**Fig. 4G** and **Fig. S4**). Consistently, immunofluorescence staining independently confirmed increased accumulation of CD8⁺ and CD4⁺ T cells within treated tumors (**Fig. 4H**). Collectively, these findings are consistent with the established role of DDR1 in promoting collagen fiber alignment and restricting T cell infiltration [2], and further demonstrate that pharmacological DDR1 depletion by YLJ-4-49 disrupts collagen fiber organization and enhances the intratumoral accumulation of effector T cells.

### DDR1 degradation improves CAR T cell activity in solid tumor models

The ability of YLJ-4-49 to remodel collagen architecture and enhance intratumoral T cell accumulation prompted us to investigate whether pharmacological DDR1 depletion could improve the efficacy of chimeric antigen receptor (CAR) T cell therapy. Using a HER2-directed CAR T cell system, we established HER2-expressing NCI-H23 cells (NCI-H23-HER2) and confirmed that HER2 expression sensitized these cells to HER2-directed CAR T cell cytotoxicity in vitro (**Fig. S5A**). In SCID mice bearing NCI-H23-HER2 xenografts, intraperitoneal administration of YLJ-4-49 alone did not significantly inhibit tumor growth (**Fig. 5A**), consistent with a limited direct antitumor effect in the absence of functional adaptive immunity (**Fig. 4A**). Notably, combining YLJ-4-49 with adoptively transferred HER2 CAR T cells resulted in improved tumor control compared with CAR T cell therapy alone (**Fig. 5A**). The combination was well tolerated, with no appreciable body-weight loss throughout the treatment period (**Fig. S5B**). Flow cytometric analysis further revealed increased intratumoral abundance of both total and functional CAR T cells following YLJ-4-49 treatment (**Fig. 5B**), suggesting that the enhanced antitumor efficacy was accompanied by improved accumulation of engineered effector T cells within tumors.

**Figure 5.**
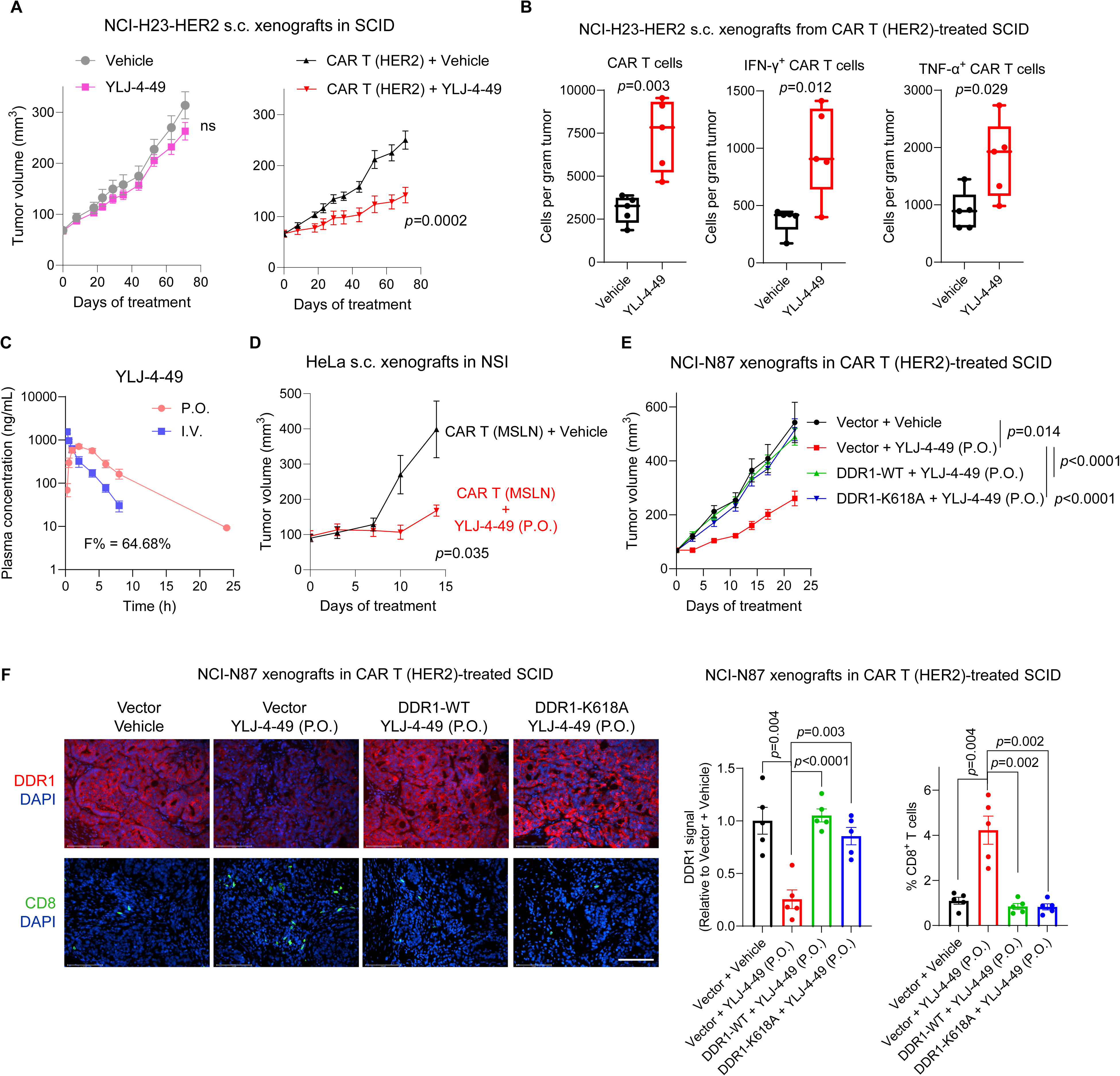
Orally bioavailable YLJ-4-49 enhances CAR T cell antitumor activity, an effect reversed by DDR1 re-expression. **(A)** Growth of subcutaneous NCI-H23-HER2 xenografts in SCID mice treated with vehicle or YLJ-4-49 (20 mg/kg, intraperitoneally, every other day), either without CAR T cell transfer (left) or following HER2-directed CAR T cell transfer (right). *n* = 5 mice per group. **(B)** Flow cytometric quantification of total, IFN-γ⁺, and TNF-α⁺ CAR T cells in NCI-H23-HER2 tumors from mice treated in (A). **(C)** Plasma concentration-time profile of YLJ-4-49 following oral (P.O.) or intravenous (I.V.) administration at 7 mg/kg and 1.5 mg/kg, respectively, in rats. *n* = 3 rats per group. F%, oral bioavailability. **(D)** Growth of subcutaneous HeLa xenografts in NSI mice receiving mesothelin (MSLN)-directed CAR T cells with vehicle or YLJ-4-49 (20 mg/kg, orally, every other day). *n* = 5 mice per group. **(E)** Growth of NCI-N87 xenografts expressing vector, DDR1-WT, or kinase-inactive DDR1-K618A in SCID mice receiving HER2-directed CAR T cells. Groups received vehicle or YLJ-4-49 (20 mg/kg, orally, every other day). *n* = 5 mice per group. **(F)** Representative DDR1 and CD8 immunofluorescence images (left) of the NCI-N87 tumors and quantification (right) of relative DDR1 signal and CD8⁺ cell percentage in tumors from mice treated in (E). DDR1 is red, CD8 is green, and DAPI is blue. *n* = 5 mice per group. Statistical significance was determined using unpaired Student’s t-tests with Bonferroni’s correction for multiple comparisons. ns, not significant. All data are presented as mean ± SEM, except for (B), which is presented as box-and-whisker plots, and (C), which is presented as mean ± SD.

An important potential advantage of YLJ-4-49 as a monovalent small-molecule DDR1 degrader is its suitability for oral administration. Pharmacokinetic profiling demonstrated substantial systemic exposure following oral dosing (**Fig. 5C**), with an oral bioavailability of 64.68%, a half-life (t₁/₂) of 3.07 hours, and a maximum plasma concentration (Cmax) of 712.11 ng/mL (**Fig. S5C**). We therefore investigated whether orally administered YLJ-4-49 could similarly potentiate CAR T cell therapy in an independent tumor model targeting a distinct antigen. In NOD-scid-IL2Rγ−/− (NSI) mice bearing HeLa cervical carcinoma xenografts, oral administration of YLJ-4-49 enhanced the antitumor efficacy of mesothelin (MSLN)-directed CAR T cells, resulting in improved tumor control compared with CAR T cell therapy alone (**Fig. 5D**). Consistently, YLJ-4-49 treatment significantly increased the proportion of intratumoral CAR T cells (**Fig. S5D**), suggesting enhanced accumulation of engineered T cells within the tumor microenvironment. Together, these findings demonstrate that YLJ-4-49 potentiates CAR T cell therapy across distinct tumor models and target antigens, with its therapeutic benefit preserved following oral administration.

We next investigated whether DDR1-mediated resistance to CAR T cell therapy requires its kinase activity. To address this, we established HER2-positive NCI-N87 gastric cancer xenografts ectopically expressing either wild-type DDR1 (DDR1-WT) or a kinase-inactive mutant (DDR1-K618A) [35]. In SCID mice receiving HER2 CAR T cells, oral administration of YLJ-4-49 markedly improved tumor control in the vector-control group, whereas expression of either wild-type or kinase-inactive DDR1 largely abrogated this therapeutic benefit (**Fig. 5E**). Consistently, immunofluorescence analysis revealed that YLJ-4-49 reduced tumoral DDR1 abundance and increased CD8⁺ T cell accumulation in vector-control tumors (**Fig. 5F**). By contrast, tumors expressing either wild-type DDR1 or DDR1-K618A retained higher DDR1 protein levels following treatment and exhibited reduced CD8⁺ T cell accumulation (**Fig. 5F**). The comparable effects of wild-type and kinase-inactive DDR1 support a kinase-independent role for DDR1 in restricting T cell infiltration and limiting the efficacy of CAR T cell therapy. Notably, no appreciable changes in body weight were observed across treatment groups, showing that the combination of YLJ-4-49 and CAR T cell therapy was well tolerated in these preclinical models (**Fig. S5E**). Collectively, these findings establish pharmacological DDR1 depletion as a promising strategy to enhance CAR T cell accumulation and antitumor activity in solid tumors, with the added potential for oral administration.

## Discussion

Our study identifies pharmacological induction of endogenous DDR1 turnover as a strategy to overcome collagen-associated immune exclusion and enhance CAR T cell therapy in solid tumors. We demonstrate that YLJ-4-49, an orally bioavailable monovalent degrader, promotes NEDD4L-dependent DDR1 internalization and lysosomal degradation. In vivo, DDR1 depletion disrupted collagen architecture, increased intratumoral accumulation of effector T cells, and enhanced both endogenous and CAR T cell-mediated tumor control. These findings connect a defined mechanism of receptor degradation with remodeling of the tumor microenvironment and establish a pharmacological approach to targeting the kinase-independent functions of DDR1.

Previous work established that the extracellular domain of DDR1 promotes collagen fiber alignment and immune exclusion independently of its intracellular kinase domain in breast cancer [2]. This finding revealed a role for DDR1 in organizing a physical barrier to antitumor immunity. Our study provides additional evidence for the broader relevance of this mechanism. DDR1 expression was inversely associated with cytotoxic T cell-associated genes, including *CD8A*, *IFNG*, and *GZMB*, across pancreatic, lung, colorectal, and metastatic prostate cancer datasets. In the syngeneic TRAMP-C2 prostate cancer model, both genetic and pharmacological DDR1 depletion markedly suppressed tumor growth in immunocompetent hosts, whereas these effects did not reach statistical significance in immunodeficient hosts. Pharmacological treatment also reduced collagen fiber alignment and increased intratumoral CD4⁺ and CD8⁺ T cell abundance. Together, these observations support a broader contribution of DDR1 to tumor immune resistance and provide a rationale for therapeutically targeting receptor abundance.

The kinase-independent activity of DDR1 exposes an important limitation of conventional kinase-directed pharmacology: inhibition of receptor phosphorylation does not necessarily eliminate the extracellular functions that sustain immune exclusion [2, 12]. Consistent with this distinction, the related DDR1 inhibitor 7rh suppressed DDR1 phosphorylation and downstream signaling in our experiments but had little effect on total receptor abundance, whereas YLJ-4-49 reduced both phosphorylated and total DDR1. The functional relevance of receptor abundance was further demonstrated by our rescue experiments. Expression of either wild-type DDR1 or the kinase-inactive DDR1-K618A mutant counteracted the benefit of YLJ-4-49 in the HER2 CAR T cell model and reduced intratumoral T cell accumulation. These findings support a kinase-independent contribution of DDR1 to CAR T cell resistance and explain why receptor depletion offers a mechanistic advantage over inhibition of catalytic activity alone.

Previous efforts to target the extracellular functions of DDR1 have provided compelling proof of concept, while leaving opportunities to improve the pharmacological approach. Extracellular-domain-directed antibodies, including PRTH-101, disrupt collagen alignment and enhance intratumoral T cell infiltration [13]. However, PRTH-101 inhibits receptor activation and shedding without reducing total DDR1 abundance [13], and antibody-based treatment requires parenteral administration [15]. DDR1-directed degraders have extended these approaches to protein removal: the PROTAC DP1 promoted immune-cell infiltration into tumors [16], and the peptide-based LYTAC DTPC targeted both membrane-bound and shed extracellular DDR1 to relieve immune exclusion [18]. Nevertheless, achieving effective receptor degradation together with suitable oral exposure through bifunctional degraders remains an important development challenge [19].

In contrast to heterobifunctional degraders, monovalent protein degraders induce target degradation through a single small-molecule scaffold without requiring two distinct binding moieties [20]. These compounds generally offer favorable drug-like properties, including lower molecular weight and potentially improved cellular permeability, while avoiding the hook effect associated with heterobifunctional degraders. Although numerous monovalent degraders have been reported, including the immunomodulatory drug thalidomide and the selective estrogen receptor degrader fulvestrant, many were identified through serendipitous phenotypic screening or subsequent mechanistic characterization of previously established compounds, rather than prospective, rational discovery. The ability to systematically identify monovalent degraders against predefined therapeutic targets therefore remains a major bottleneck in targeted protein degradation. Here, by generating an inhibitor analog library against a selected kinase and integrating it with HiBiT-based target degradation screening, we identified YLJ-4-49, a monovalent DDR1 degrader with favorable oral bioavailability. This work establishes the combination of inhibitor analog library generation and HiBiT-based degradation screening as a viable strategy for the prospective discovery of monovalent kinase degraders. Importantly, YLJ-4-49 also addresses a key pharmacological limitation of previous DDR1-targeting approaches by enabling effective DDR1 degradation following oral administration. Its ability to enhance CAR T cell efficacy further highlights its therapeutic potential as an orally available adjunct to adoptive cellular therapy.

A distinguishing mechanistic feature of YLJ-4-49 is its engagement of endogenous machinery that regulates DDR1 trafficking and turnover. NEDD4L was previously implicated in DDR1 degradation in nasal epithelial cells, establishing a biological connection between this ubiquitin ligase and DDR1 stability [22]. Our findings show that this relationship can be exploited pharmacologically in cancer cells. YLJ-4-49 enhanced DDR1-NEDD4L association, while NEDD4L depletion impaired both receptor internalization and subsequent degradation. The involvement of dynamin 2 and caveolin-1, together with sequential localization of DDR1 to early endosomal, late endosomal, and lysosomal compartments, supports a mechanism involving receptor uptake and endolysosomal trafficking. The dispensability of proteasomal activity and ATG7-dependent autophagy further distinguishes this mechanism from proteasome-directed and autophagy-tethering degradation strategies [16, 17]. These results establish endogenous receptor turnover as a pharmacologically accessible route for reducing DDR1 abundance without incorporating a separate degradation-recruiting moiety.

The CAR T cell findings substantially extend the therapeutic implications of this work. YLJ-4-49 enhanced the antitumor efficacy of CAR T cells targeting distinct antigens across multiple cancer models. Improved tumor control was accompanied by increased intratumoral accumulation of CAR T cells, including functional effector populations. These results support the potential of DDR1 degradation to augment diverse CAR T cell therapies and identify DDR1-dependent tumor architecture as a therapeutically actionable barrier to cellular immunotherapy. Oral activity further strengthens the translational rationale for this strategy. YLJ-4-49 achieved approximately 65% oral bioavailability, and oral administration enhanced CAR T cell efficacy in vivo. These findings provide experimental support for developing an orally administered adjunct to cellular immunotherapies. The favorable tolerability observed under the tested regimens further supports its advancement toward clinical evaluation.

Collectively, our findings establish an orally active approach to DDR1 degradation that targets a kinase-independent barrier to antitumor immunity. By promoting NEDD4L-dependent receptor internalization and lysosomal turnover, YLJ-4-49 links pharmacological DDR1 depletion to collagen remodeling, increased effector T cell accumulation, and improved CAR T cell efficacy (**Fig. 6**). This work provides a mechanistic and preclinical foundation for combining DDR1 degradation with cellular immunotherapy to improve tumor control in solid cancers.

**Figure 6.**
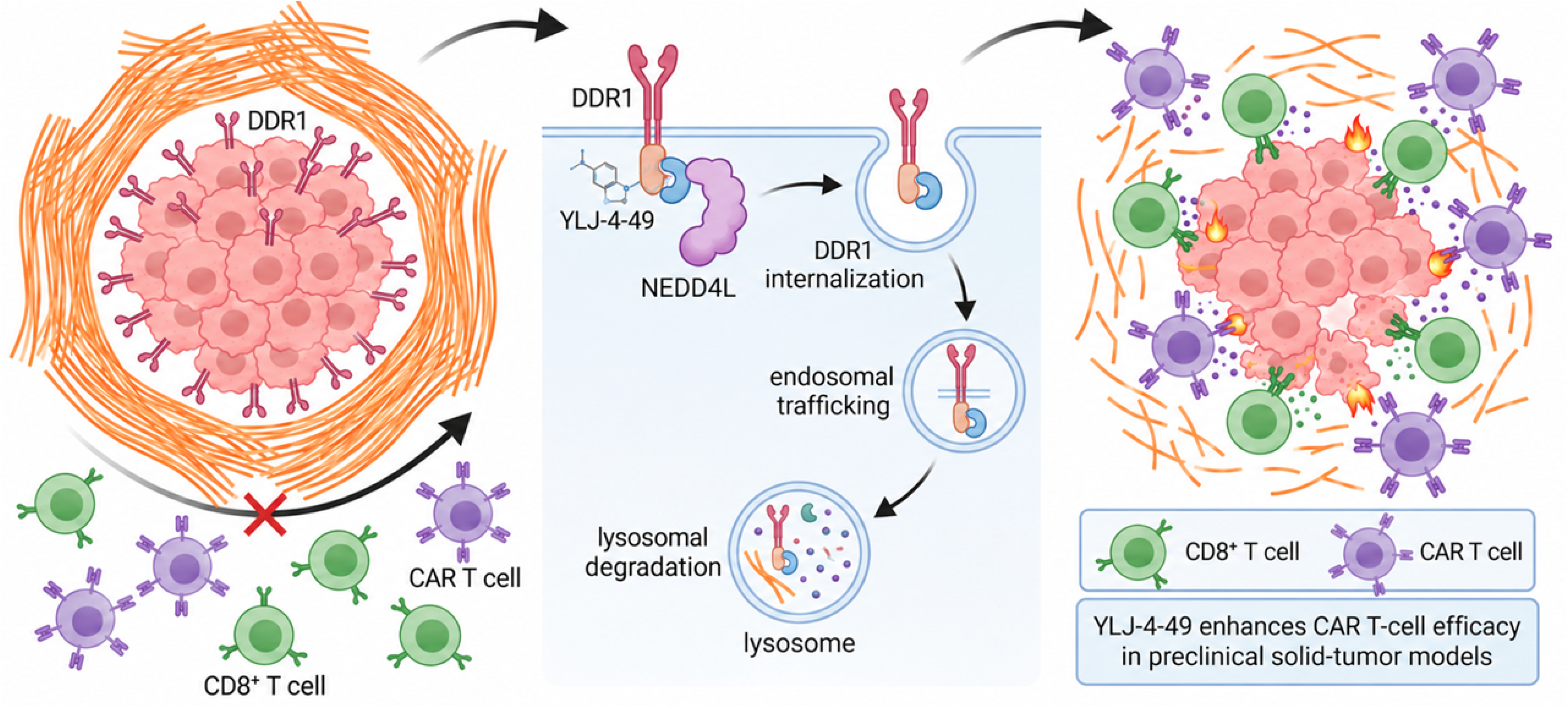
Model of YLJ-4-49-mediated DDR1 degradation and enhancement of antitumor T cell responses. **Left:** Tumor-cell DDR1 promotes collagen fiber alignment, forming a physical barrier that restricts the infiltration of CD8⁺ T cells and CAR T cells into tumors. **Middle:** YLJ-4-49, an orally bioavailable monovalent degrader, binds to the kinase pocket of DDR1, enhances its association with the E3 ubiquitin ligase NEDD4L, and promotes receptor internalization, followed by endosomal trafficking and lysosomal degradation. **Right:** YLJ-4-49-mediated DDR1 depletion disrupts collagen fiber alignment, facilitating intratumoral infiltration of CD8⁺ T cells and CAR T cells, thereby enhancing tumor cell killing and improving tumor control. Orange fibers represent collagen; pink cells, tumor cells; green cells, CD8⁺ T cells; and purple cells, CAR T cells.

## Methods

### Cell lines and reagents

Human cancer cell lines, including A549, MDA-MB-231, HEK293T, RKO, NCI-N87, MDA-MB-468, HCC38, NCI-H23, and HeLa, as well as the murine prostate cancer cell lines Myc-CaP and TRAMP-C2, were obtained from the American Type Culture Collection (ATCC). The human pancreatic cancer cell line T3M-4 was obtained from AcceGen Biotech. All cell lines were maintained under culture conditions recommended by their respective suppliers. Cell line identities were authenticated by genotyping performed through the Labcorp Cell Line Authentication Testing Division. All cell cultures were routinely screened for mycoplasma contamination at two-week intervals.

Bafilomycin A1 (HY-100558), chloroquine (HY-17589A), bortezomib (HY-10227), carfilzomib (HY-10455), cycloheximide (CHX; HY-12320), and apilimod (HY-14644) were purchased from MedChemExpress. Small interfering RNAs (siRNAs) targeting human *NEDD4L* were synthesized by Tsingke Biotechnology Co., Ltd. (Beijing, China) for transient knockdown. The siRNA sequences were as follows: sense, 5′-CAUGUUCUGCAUAGACGAA-3′; antisense, 5′-UUCGUCUAUGCAGAACAUG-3′.

### Plasmids and stable cell lines

Stable cell lines were established using lentiviral transduction as previously described [36]. Single-guide RNAs (sgRNAs) targeting early coding exons of the genes of interest were designed and screened for potential off-target activity using Off-Spotter (https://cm.jefferson.edu/Off-Spotter/). Candidate sgRNAs with the lowest predicted off-target potential were selected for subsequent experiments, and their sequences are provided in **Table S1**. Selected sgRNAs were cloned into the lentiCRISPR v2 vector (Addgene, #52961) using Golden Gate assembly, and the resulting constructs were verified by Sanger sequencing. For ectopic DDR1 expression, the DDR1 coding sequence was amplified from T3M-4-derived cDNA and inserted into the pLenti CMVie-IRES-BlastR vector (Addgene, #119863). The kinase-inactive DDR1 mutant (K618A) was generated by PCR-based site-directed mutagenesis using the wild-type DDR1 construct as a template. All expression constructs were sequence-verified by Sanger sequencing. Lentiviral particles were produced by co-transfecting HEK293T cells with the respective lentiviral constructs and the packaging plasmids pRSV-REV (Addgene, #12253), pMDLg/pRRE (Addgene, #12251), and pMD2.G (Addgene, #12259). Virus-containing supernatants were collected and passed through a 0.22-µm filter to remove cellular debris. Target cells were subsequently transduced with the filtered lentiviral supernatants in the presence of 4 µg/mL polybrene (Sigma-Aldrich, #H9268). At 24 hours post-transduction, cells were subjected to antibiotic selection using either blasticidin S (Thermo Fisher Scientific, #A1113903) or puromycin (Thermo Fisher Scientific, #A1113803), as appropriate for the corresponding lentiviral vector. All established stable cell lines were routinely screened for mycoplasma contamination at two-week intervals.

To generate stable *Ddr1*-knockout cell lines, plasmids encoding the sgRNAs against *Ddr1* were introduced into target cells using Lipofectamine 3000 (Thermo Fisher Scientific, #L3000001). At 24 hours post-transfection, cells were subjected to puromycin selection. Individual surviving cells were subsequently isolated into 96-well plates using a Sony SH800S cell sorter and expanded to establish clonal cell lines. Successful gene editing and loss of target protein expression were verified by Sanger sequencing and immunoblot analysis, respectively.

### Animal experiments

Mice were maintained under standard housing conditions, with no more than five animals per cage and ad libitum access to regular chow and water. Nesting materials and shelters were provided for environmental enrichment. Animal rooms were maintained on a 12-hour light/dark cycle, with controlled temperature (20-26.1 °C) and relative humidity (30-70%). C57BL/6 mice (strain 027) and CB17-SCID mice (strain 236) were purchased from Charles River Laboratories, whereas NOD.Cg-*Prkdc*^scid^ *Il2rg*^tm1Wjl^/SzJ (NSG; stock no. 005557) mice were obtained from The Jackson Laboratory. For subcutaneous tumor implantation, 5 × 10⁶ cancer cells suspended in a 1:1 (v/v) mixture of phosphate-buffered saline (PBS) and Matrigel were injected. TRAMP-C2 tumors and NCI-H23 and NCI-N87 xenografts were established in male mice, while HeLa xenografts were established in female mice. Treatment was initiated when tumors reached approximately 50–100 mm³. The vehicle formulation consisted of 5% dimethyl sulfoxide (DMSO) and 95% diluent containing polyethylene glycol 400 (PEG400; MedChemExpress, HY-Y0873A), Solutol HS15 (MedChemExpress, HY-Y1893), and water at a volumetric ratio of 2:1:6. Mice received YLJ-4-49 or the corresponding vehicle by oral gavage or intraperitoneal injection every other day, as indicated for each experiment. Animal experiments involving mesothelin (MSLN)-targeted CAR T cells were conducted at the Laboratory Animal Center of the Guangzhou Institutes of Biomedicine and Health (GIBH). All animal procedures were approved by the Institutional Animal Care and Use Committee (IACUC) of GIBH. NOD-scid-IL2Rγ−/− (NSI) mice [37] were housed in specific pathogen-free (SPF) conditions with autoclaved food and water. Subcutaneous flank tumors were established by injecting 1 × 10⁶ of the indicated tumor cells in 100 μL of PBS. When tumor volumes reached approximately 50–100 mm³, mice were randomly assigned to the indicated treatment groups and individually identified using numbered labels. The indicated CAR T cells (5 × 10⁶ cells in 200 μL of PBS) were then administered systemically via intravenous injection. Body weight and tumor volume were monitored twice weekly, and tumor volume was calculated using the formula (length × width²)/2. At the study endpoint, all mice were euthanized, and tumors were harvested and weighed. Tumor tissues were subsequently processed to assess CAR T cell infiltration by flow cytometry and immunohistochemistry.

### Compounds and screening

A library of 188 structurally diverse small molecules was screened for DDR1-degrading activity using a HiBiT-based luminescence assay in A549 cells endogenously expressing HiBiT-tagged DDR1 (A549-HiBiT-DDR1). The cell line was generated by tagging the endogenous DDR1 gene with HiBiT to enable quantitative monitoring of cellular DDR1 protein abundance. Cells were seeded in 384-well plates at 2,000 cells per well in 50 μL of culture medium. After 24 hours, compounds were dispensed using an Echo acoustic liquid handler. The 188 compounds, prepared at a stock concentration of 3 mM, were added at a final concentration of 300 nM, and the plates were incubated at 37 °C for an additional 24 hours. Subsequently, 20 μL of lysis buffer was added to each well, and luminescence signals were measured using the NanoBiT system. DDR1 protein abundance was quantified based on HiBiT luminescence and normalized to DMSO-treated controls. YLJ-4-49 was selected for further characterization based on its potent DDR1-degrading activity. Raw screening data are provided in **Tables S2** and **S3**.

### Kinase profiling

The kinase selectivity of YLJ-4-49 was evaluated using a profiling panel comprising 340 kinases. Inhibitory activity against each kinase was expressed as the percentage inhibition relative to the corresponding assay controls. YLJ-4-49 was serially diluted from a 10 mM DMSO stock to a concentration of 0.1 mM (100-fold the final assay concentration). Identical dilutions were prepared for the positive-control compounds. All assays were performed in 384-well plates at 25 °C.

For the homogeneous time-resolved fluorescence (HTRF) assay, the assay buffer consisted of 1× buffer supplemented with 5 mM MgCl₂, 1 mM MnCl₂, 12.5 nM SEB, and 1 mM DTT. Briefly, 50 nL of compound was dispensed into each well using an Echo 655 acoustic liquid handler, followed by the addition of 2.5 μL of 2× kinase and metal solution. After incubation for 10 minutes, 2.5 μL of 2× substrate and ATP solution was added, and the reaction was incubated for an additional 60 minutes. Subsequently, 5 μL of HTRF detection mixture containing XL665 and the corresponding antibody was added, followed by incubation for 60 minutes. Fluorescence signals at 620 nm (Cryptate) and 665 nm (XL665) were measured using a microplate reader.

For the ADP-Glo assay, the assay buffer consisted of 50 mM HEPES, 10 mM MgCl₂, 0.01% Brij-35, 1 mM EGTA, and 2 mM DTT. The assay was initiated by dispensing 40 nL of compound into each well of a 384-well plate, followed by the addition of 2 μL of 2× kinase and metal solution. After incubation at 25 °C for 10 minutes, 2 μL of 2× substrate and ATP solution was added, and the reaction was incubated for 60 minutes. To terminate the kinase reaction and deplete residual ATP, 4 μL of ADP-Glo reagent was added, followed by incubation at 25 °C for 40 minutes. Subsequently, 8 μL of Kinase Detection reagent was added, and the plates were incubated for an additional 40 minutes. Luminescence signals were then measured using a microplate reader.

For data analysis, the reaction control (1% DMSO) was defined as 0% inhibition, whereas the background control containing 10 μM positive-control inhibitor was defined as 100% inhibition. Percentage inhibition for each test compound was calculated using the following formula: % Inhibition = 100% - (Compound - positive control) / (negative control - positive control) * 100%. Raw data of the kinase profiling are provided in **Table S4**.

### Transfection

Cells were plated in six-well plates at 30-40% confluence and maintained overnight. For siRNA-mediated gene silencing, Lipofectamine RNAiMAX (Thermo Fisher Scientific, #13778075) was diluted in Opti-MEM (Thermo Fisher Scientific, #31985062) and mixed with an equal volume of Opti-MEM containing siRNA targeting *NEDD4L*. Following a 5-minute incubation at room temperature to allow formation of transfection complexes, the mixture was added to the cells.

### Flow cytometry

Flow cytometry was performed as previously described [26, 36, 38]. Briefly, tumor tissues were weighed, mechanically minced, and enzymatically dissociated in PBS supplemented with 2% FBS, 0.5 mg/mL collagenase D (Roche, #COLLD-RO), and 0.25 mg/mL DNase I (Roche, #10104159001) for 30 minutes at 37 °C. The resulting suspensions were passed through 70-µm cell strainers and subjected to density-gradient centrifugation using Lymphoprep (STEMCELL Technologies, #07851). Cells collected from the interphase were washed with MACS buffer and resuspended in RPMI 1640 medium (Gibco, #11875093) supplemented with 10% FBS, 50 U/mL penicillin–streptomycin, 10 mM HEPES, and 27.5 µM β-mercaptoethanol. For intracellular cytokine analysis, cells were stimulated with 200 ng/mL phorbol 12-myristate 13-acetate (PMA), 1,000 ng/mL ionomycin, 1× brefeldin A, and 1× monensin for 4 hours at 37 °C. Following stimulation, cells were washed with PBS and incubated with Zombie Green viability dye (BioLegend, #423112). Fc receptors were blocked using anti-mouse CD16/32 (BioLegend, #156604), followed by surface antibody staining in MACS buffer for 10 minutes at room temperature. Cells were subsequently washed and processed for intracellular staining using the Foxp3/Transcription Factor Staining Buffer Set (Thermo Fisher Scientific, #00-5523-00) according to the manufacturer’s protocol. Intracellular antibodies were applied for 12 minutes at room temperature, followed by washing with 1× permeabilization buffer. Samples were acquired on a BD LSRFortessa flow cytometer, with Absolute Counting Beads (Thermo Fisher Scientific, #C36950) included for cell quantification. For TRAMP-C2 tumors, surface staining was performed using antibodies against CD90.2 (BioLegend, #140327), CD8 (BioLegend, #100742), and CD4 (BD Biosciences, #553051); and intracellular staining was performed using antibodies against IFN-γ (BD Biosciences, #562333) and TNF-α (BioLegend, #506324). To assess cytokine production by tumor-infiltrating GFP-expressing human CAR T cells, single-cell suspensions prepared from tumor xenografts were stimulated and processed for intracellular staining as described above. Cells were stained with anti-human IFN-γ (BD Biosciences, #554701) and anti-human TNF-α (BD Biosciences, #562783). For measuring intratumoral MSLN-targeted CAR T cells, the cell suspensions were stained with anti-human CD3 (clone UCHT1), anti-human CD4 (clone OKT4), and anti-human CD8 (clone OKT8). All antibodies were acquired from BioLegend (San Diego, CA, USA). Samples were analyzed using a BD LSRFortessa flow cytometer and all flow cytometry datasets were processed and analyzed using FlowJo software (version 10.8.1).

### Quantitative reverse transcription PCR (qRT-PCR)

Total RNA was isolated from cultured cells using QIAzol Lysis Reagent and the RNeasy Mini Kit (QIAGEN) according to the manufacturer’s instructions. Complementary DNA (cDNA) was synthesized using the Maxima First Strand cDNA Synthesis Kit (Thermo Fisher Scientific, #K1671). Quantitative PCR was subsequently performed using Fast SYBR Green Master Mix (Thermo Fisher Scientific, #4385612) on a QuantStudio 7 Pro real-time PCR system (Thermo Fisher Scientific). Transcript abundance was normalized to *GAPDH* expression, and relative gene expression was calculated using the 2^−ΔΔCt^ method. The primer sequences were as follows: *DDR1* forward: GGTGCTGATGCTCTGTAGGG; *DDR1* reverse: CGTGTTGAGTGCATCCTCTG; *GAPDH* forward: CAGGAGGCATTGCTGATGAT; *GAPDH* reverse: GAAGGCTGGGGCTCATTT.

### Immunoprecipitation

For immunoprecipitation, cells were cultured in 150-mm dishes to approximately 80% confluence, washed three times with ice-cold PBS, and lysed in 700 µL of buffer containing 50 mM Tris-HCl (pH 7.5), 120 mM NaCl, 1 mM EDTA, and 1% NP-40, supplemented with a protease inhibitor cocktail (Cell Signaling Technology, #5871). Cell lysates were sonicated at 20% amplitude for three cycles of 10 seconds, with 10-second intervals, followed by centrifugation at 14,000 × g for 10 minutes at 4 °C. The resulting supernatants were collected, and protein concentrations were determined. Lysates were precleared with 0.5 µg control IgG and 40 µL Protein A/G PLUS-Agarose beads (Santa Cruz Biotechnology, #sc-2003) for 30 minutes at 4 °C. Following centrifugation at 1,000 × g for 30 seconds, approximately 200 µg of protein was reserved as input, whereas 1 mg of protein was incubated overnight at 4 °C with 2 µg anti-DDR1 polyclonal antibody (Thermo Fisher Scientific; PA5-80547) or the corresponding control IgG. Immune complexes were subsequently captured with 40 µL Protein A/G PLUS-Agarose beads for 3 hours at 4 °C. The beads were washed four times with buffer containing 20 mM Tris-HCl (pH 7.5), 100 mM NaCl, 1 mM EDTA, and 0.5% NP-40. Bound proteins were eluted in 50-100 µL of reducing Laemmli SDS sample buffer by heating at 70 °C for 10 minutes and subsequently analyzed by immunoblotting. For mass spectrometry analysis, MDA-MB-231 cells stably overexpressing DDR1-GFP were used. The cells stably overexpressing DDR1-GFP were treated with 150 nM YLJ-4-49 or DMSO in the presence of 0.2 μM bafilomycin A1 (Baf A1) for 12 hours. Cell lysates were incubated overnight at 4 °C with Anti-GFP (Green Fluorescent Protein) mAb-Magnetic Agarose (MBL, D153-10) according to the manufacturer’s immunoprecipitation protocol. After removal of the residual wash buffer, the beads were collected and stored at −80 °C until digestion and mass spectrometry analysis. During data analysis, proteins identified with fewer than two unique peptides and proteins with more than 50% missing values were excluded to ensure confident protein identification.

### Immunofluorescence

Immunofluorescence staining was performed to assess tumor-infiltrating T cells and the subcellular localization of DDR1. For the detection of T cell infiltration in tumor tissues, sections were stained with species-specific antibodies against human CD8α (Abcam, #ab237709), human CD4 (Abcam, #ab133616), mouse CD8α (Cell Signaling Technology, #40345), or mouse CD4 (Cell Signaling Technology, #25229), as appropriate for the corresponding tumor models. To investigate DDR1 intracellular trafficking, cultured cancer cells were fixed, permeabilized, and stained with anti-DDR1 (Cell Signaling Technology, #5583S; 1:400) together with antibodies recognizing early endosome antigen 1 (EEA1; Abcam, #ab70521; 1:400), Rab7 (Cell Signaling Technology, #95746T; 1:100), or lysosome-associated membrane protein 1 (LAMP1; Abcam, #ab25630; 1:20) in separate staining experiments. NEDD4L localization was additionally examined using the anti-NEDD4L antibody (Santa Cruz, sc-514954; 1:100). Following primary antibody incubation, samples were washed and incubated with appropriate fluorophore-conjugated secondary antibodies (Jackson ImmunoResearch Laboratories; 1:500). Nuclei were counterstained with DAPI, and fluorescence images were acquired by microscopy. Quantitative image analysis was performed using Fiji (ImageJ) software.

### Immunoblot analysis

Whole-cell protein extracts were prepared by washing cells with PBS and lysing them in RIPA buffer (Thermo Fisher Scientific, #89901) supplemented with protease inhibitors (Cell Signaling Technology, #5871). Lysates were sonicated and clarified by centrifugation to remove insoluble material. Protein concentrations were measured using the Pierce BCA Protein Assay Kit (Thermo Fisher Scientific, #23227). Equivalent amounts of protein were resolved by SDS-PAGE and transferred onto polyvinylidene difluoride (PVDF) membranes (Merck, #IPVH00010). After blocking, membranes were incubated with primary antibodies overnight at 4 °C, washed with Tris-buffered saline containing 0.1% Tween 20 (TBST), and incubated with HRP-conjugated secondary antibodies. Following additional washes, immunoreactive bands were detected using a chemiluminescent substrate (Thermo Fisher Scientific, #34096) and imaged on a ChemiDoc XRS+ Imaging System (Bio-Rad).

Primary antibodies included anti-DDR1 (Cell Signaling Technology, #5583S), anti-phospho-DDR1 (Tyr792; Cell Signaling Technology, #64289), anti-DDR2 (Cell Signaling Technology, #25814), anti-phospho-Src (Tyr416; Cell Signaling Technology, #2101), anti-phospho-STAT5 (Tyr694; Cell Signaling Technology, #4322), anti-EphA5 (Thermo Fisher Scientific, #PA5-89694), anti-EphA6 (Thermo Fisher Scientific, #PA5-14584), anti-EphA8 (Proteintech, #13724-1-AP), anti-dynamin 2 (Cell Signaling Technology, #90438), anti-caveolin-1 (Cell Signaling Technology, #3267), anti-endophilin-A2 (Proteintech, #27014-1-AP), anti-clathrin heavy chain (Cell Signaling Technology, #4796), anti-AP2A1 (Proteintech, #29887-1-AP), anti-ATG7 (Cell Signaling Technology, #8558), anti-NEDD4L (Cell Signaling Technology, #4013), and anti-HER2 (Cell Signaling Technology, #2165). HRP-conjugated antibodies against GAPDH (Cell Signaling Technology, #3683S) and vinculin (Cell Signaling Technology, #18799S) were used as loading controls.

### Spectral Shift (SpS) binding assay

The binding affinity of YLJ-4-49 for the DDR1 kinase domain was evaluated using the SpS binding assay. Purified recombinant DDR1 kinase domain was fluorescently labeled using an N-hydroxysuccinimide labeling kit (NanoTemper Technologies #NT-L021) and maintained at a constant concentration. Serial dilutions of YLJ-4-49 were prepared in PBST and incubated with the labelled DDR1 protein to establish binding equilibrium. The samples were subsequently loaded into capillaries and analyzed using a Monolith instrument (NanoTemper Technologies). Binding-dependent changes in fluorescence signals were monitored across increasing concentrations of YLJ-4-49. The resulting fluorescence signals were normalized and fitted to a binding model using MO.Affinity Analysis software (version 2.3) to determine the equilibrium dissociation constant (*K*_d_). YLJ-4-49 exhibited high-affinity binding to the DDR1 kinase domain, with a calculated *K*_d_ of 44.9 nM.

### Protein expression and purification

The kinase domain of human DDR1 (DDR1-KD, residues 564–876) was expressed in Sf9 insect cells using a baculovirus expression system. Cells were harvested by centrifugation and lysed in buffer containing 20 mM Tris-HCl (pH 8.0), 300 mM NaCl, and 1 mM TCEP. The supernatant was subjected to Ni-NTA affinity chromatography, followed by TEV protease cleavage to remove the His tag. The cleaved protein was further purified by reverse Ni-affinity chromatography and size-exclusion chromatography using a buffer containing 20 mM Tris-HCl (pH 8.0), 150 mM NaCl, and 1 mM DTT. The purified protein was concentrated and stored at -80 °C.

### Crystallization and structure determination

Purified recombinant human DDR1 kinase domain was incubated with the respective compounds at a molar ratio of 1:5 (protein/compound) at 18 °C for 30 min. The resulting protein-compound complexes were concentrated and subjected to crystallization using the sitting-drop vapor-diffusion method. Crystals of the DDR1–7rh complex were obtained in 0.1 M SPG buffer (pH 5.4) containing 24% PEG 1500, whereas crystals of the DDR1–YLJ-4-49 complex were obtained in 0.1 M SPG buffer (pH 5.0) containing 22% PEG 1500. Crystals were cryoprotected in the corresponding reservoir solution supplemented with 20% glycerol and flash-frozen in liquid nitrogen. X-ray diffraction data were collected at the Shanghai Synchrotron Radiation Facility (SSRF) and processed using XDS, POINTLESS, and AIMLESS. The crystal structures were determined by molecular replacement using PHASER in the CCP4 suite. Ligand geometry restraints were generated using Jligand, and iterative model building and refinement were performed using COOT and PHENIX. Structural figures were generated using PyMOL.

### Cellular thermal shift assay (CETSA)

CETSA was performed to assess the interaction between YLJ-4-49 and DDR1 in intact cells. Myc-CaP cells were treated with DMSO or YLJ-4-49 (0.3 µM) for 2 hours at 37 °C. Following treatment, cells were harvested by trypsinization, washed with ice-cold PBS, and resuspended in PBS supplemented with protease inhibitors. Cell suspensions were aliquoted into PCR tubes (50 µL per tube, in duplicate) and heated at the indicated temperatures for 3 minutes, followed by cooling at room temperature for 3 minutes. Duplicate samples were pooled, snap-frozen in liquid nitrogen, and subjected to two additional freeze–thaw cycles to disrupt cellular membranes. The lysates were subsequently centrifuged at 14,000 rpm for 10 minutes at 4 °C to separate soluble proteins from heat-induced aggregates. The resulting supernatants were collected, mixed with SDS sample buffer, and heated at 70 °C for 10 minutes before immunoblot analysis. DDR1 abundance in the soluble fractions was quantified by densitometry and plotted against the corresponding temperatures, with GAPDH included as a loading reference.

### CAR T cell preparation and in vitro cytotoxicity

Human HER2-CAR T cells were generated as previously described [39]. Briefly, human peripheral blood mononuclear cells (PBMCs) were activated using T Cell TransAct containing anti-CD3 and anti-CD28 antibodies (Miltenyi Biotec, #130-111-160; 10 µL per 10⁶ cells) and cultured in ImmunoCult-XF T Cell Expansion Medium (STEMCELL Technologies, #10981) supplemented with 10 ng/mL recombinant human IL-2. On day 3 after activation, cells were transduced with lentiviral vectors encoding HER2- or MSLN-specific CAR constructs in the presence of 6 µg/mL polybrene. On day 5, cells were washed twice with PBS to remove residual activation reagents and lentiviral particles, followed by expansion in ImmunoCult-XF medium supplemented with recombinant human IL-7 (10 ng/mL) and IL-15 (10 ng/mL). CAR T cells were maintained at approximately 2.5 × 10⁵ cells/mL and passaged every 3 days. Transduction efficiency was evaluated by GFP expression using flow cytometry on day 7, and CAR T cells were used for subsequent in vitro and in vivo experiments on day 9 after initial activation. For in vitro cytotoxicity assays, HER2-directed CAR T cells were co-cultured with NCI-H23 cells expressing either an empty vector or ectopic HER2. Following 48 hours of co-culture, CAR T cells were removed by washing with PBS, and the viability of the remaining tumor cells was assessed using the CellTiter-Glo assay according to the manufacturer’s instructions. For in vivo studies, SCID mice bearing subcutaneous tumor xenografts received CAR T cells (2 × 10⁶ cells per injection) via intravenous retro-orbital administration every 14 days, with or without YLJ-4-49 treatment. Tumor growth was monitored throughout the treatment period.

The third-generation anti-MSLN CAR, incorporating both CD28 and TLR2 intracellular signaling domains, has been described previously [40, 41]. Lentiviral particles were produced in HEK-293T cells by polyethyleneimine (PEI; Sigma-Aldrich, St. Louis, MO, USA)-mediated transfection. PBMCs were isolated from the peripheral blood of healthy adult donors using Lymphoprep (STEMCELL Technologies, Vancouver, Canada). T cells were negatively selected from PBMCs using a Human T Cell Isolation Kit (STEMCELL Technologies) and activated for 36 hours with TransAct (Miltenyi Biotec, Bergisch Gladbach, Germany) in GT-T551H3 medium (Takara Biotechnology, Dalian, China) supplemented with 5% fetal bovine serum (FBS), 300 IU/mL interleukin-2 (IL-2), and 1% penicillin–streptomycin. Following activation, T cells were transduced with lentiviral supernatant at a multiplicity of infection (MOI) of 5 for 12 hours. The cells were subsequently cultured in fresh GT-T551H3 medium supplemented with 5% FBS and 300 IU/mL IL-2, with fresh medium replenished every 2 days to maintain a cell density of approximately 1 × 10⁶ cells/mL. CAR expression was assessed by flow cytometry.

### Pharmacokinetic analysis

The pharmacokinetic properties of YLJ-4-49 were evaluated in male Sprague–Dawley (SD) rats following a single intravenous (I.V.) or oral (P.O.) administration. Animals were assigned to two groups and received YLJ-4-49 at 1.5 mg/kg intravenously or 7 mg/kg by oral gavage. The compound was freshly formulated on the day of administration in a vehicle comprising 5% DMSO, 5% Solutol HS15, and 90% saline. Dosing volumes were 5 mL/kg for intravenous administration and 10 mL/kg for oral administration. Animals in the oral administration group were fasted overnight before dosing, with food restored 4 hours after treatment. Blood samples (approximately 0.2 mL) were collected into sodium heparin-containing tubes at 0.083, 0.25, 0.5, 1, 2, 4, 8, and 24 hours after intravenous administration and at 0.25, 0.5, 1, 2, 4, 6, 8, and 24 hours after oral administration. Plasma was collected and stored at −80 °C until analysis. Plasma concentrations of YLJ-4-49 were determined by liquid chromatography–tandem mass spectrometry (LC-MS/MS) at Medicilon Preclinical Research (Shanghai, China). Plasma concentration–time profiles were analyzed using WinNonlin software to determine pharmacokinetic parameters, including terminal elimination half-life (t½), time to maximum plasma concentration (Tmax), maximum plasma concentration (Cmax), area under the concentration–time curve (AUC), and mean residence time (MRT). Absolute oral bioavailability was estimated by comparing dose-normalized AUC values following oral or intravenous administration.

### Second-harmonic generation (SHG)

SHG imaging was performed as previously described [2]. Briefly, tumor tissues were embedded in optimal cutting temperature (OCT) compound and stored at −80 °C. Samples were equilibrated at −20 °C for at least 2 hours before sectioning into 20-µm-thick cryosections. Tissue sections were incubated at 37 °C for 30 minutes, followed by antigen retrieval in boiling antigen-unmasking solution (Vector Laboratories, #H-3300) for 10 minutes. Nuclei were stained with TO-PRO-3 (Thermo Fisher Scientific, #T3605), and sections were mounted using Fluoromount-G mounting medium (Electron Microscopy Sciences, #17984-25). SHG imaging was performed using a Leica TCS SP8 multiphoton confocal microscope. The excitation wavelength was set to 840 nm, and collagen-associated SHG signals were collected at 420 ± 5 nm. Collagen fibers were identified and quantified using CT-FIRE software (version 2.0 beta). Fiber length was expressed in pixels, whereas collagen fiber alignment was evaluated using the coefficient of variation of fiber orientation angles, with higher values indicating greater angular dispersion and reduced fiber alignment.

### Tolerability assessment, serum chemistry, and histopathology

The tolerability of YLJ-4-49 was evaluated by monitoring body weight, serum biochemical parameters, and histopathological changes in major organs. Body weights were recorded throughout the treatment period and expressed relative to baseline measurements. Serum samples collected from vehicle- and YLJ-4-49-treated C57BL/6 mice were submitted to the University of Michigan core facility for clinical chemistry analysis. Additionally, liver, kidney, and spleen tissues were collected and processed for routine hematoxylin and eosin (H&E) staining. Tissue sections were examined by light microscopy to assess potential treatment-associated histopathological abnormalities.

### Chemical synthesis of YLJ-4-49

#### Benzyl 4-isopropyl-3-oxopiperazine-1-carboxylate (int-1)

1-Benzyloxycarbonyl-3-oxopiperazine (10 g, 42.72 mmol) was placed in a 250 mL three-necked flask and purged with argon three times. Then, 50 mL of anhydrous *N*,*N*-dimethylformamide was added to dissolve the solid. The solution was cooled in an ice bath, and sodium hydride (3.4 g, 85.43 mmol) was slowly added in portions. The mixture was stirred for 40 minutes while maintaining the ice bath, and then 2-bromopropane (8 mL, 85.43 mmol) was added dropwise under the ice bath. The mixture was slowly warmed to room temperature and reacted for 48 hours. After the reaction was confirmed complete by TLC, water was added dropwise to quench the reaction. The mixture was extracted with ethyl acetate three times, and the organic phases were combined. The combined organic phase was washed twice with saturated aqueous sodium chloride solution, dried over anhydrous sodium sulfate, and concentrated under reduced pressure. The residue was purified by column chromatography to yield 6.2 g of a white solid (52.6% yield). ^1^H NMR (500 MHz, CDCl_3_) δ 7.40 – 7.31 (m, 5H), 5.15 (s, 2H), 4.88 (p, *J* = 6.9 Hz, 1H), 4.15 (s, 2H), 3.68 (t, *J* = 5.3 Hz, 2H), 3.25 (s, 2H), 1.12 (d, *J* = 6.8 Hz, 6H).

#### 1-isopropylpiperazin-2-one (int-2)

Int-1 (5.2 g, 18.8 mmol) was placed in a 250 mL single-neck flask and dissolved in 50 mL of methanol. Palladium-on-carbon catalyst (1 g, 10% Pd dry basis, 55% water content) was added, and the system was purged with hydrogen three times. The mixture was stirred at room temperature for 48 hours. After the reaction was complete, the catalyst was filtered off through Celite, and the filtrate was concentrated under reduced pressure to yield 2.45 g of a pale yellow oil (93.3% yield). ^1^H NMR (500 MHz, CDCl_3_) δ 4.87 (h, *J* = 6.8 Hz, 1H), 3.50 (s, 2H), 3.17 (t, *J* = 5.4 Hz, 2H), 3.04 (t, *J* = 5.4 Hz, 2H), 1.95 (s, 1H), 1.09 (d, *J* = 6.8 Hz, 6H).

#### (3-nitro-5-(trifluoromethyl)phenyl)methanol (int-3)

3-Nitro-5-(trifluoromethyl)benzoic acid (10 g, 42.6 mmol) was added to a 250 mL single-neck flask. The system was purged with argon three times, and 30 mL of anhydrous tetrahydrofuran was added to dissolve the solid. The reaction flask was then cooled in an ice-water bath, and 1 M borane-tetrahydrofuran complex (100 mL, 100 mmol) was slowly added. After the addition was complete, the mixture was slowly warmed to room temperature. After 5 minutes, it was heated to 60 °C and reacted overnight. Upon completion of the reaction as monitored by TLC, the mixture was cooled to room temperature, and methanol was slowly added dropwise to the reaction system to quench the reaction. The solvent was removed by rotary evaporation, and the residual oil was purified by column chromatography to yield 9.4 g of a yellow oil (99.8% yield). ^1^H NMR (500 MHz, CDCl_3_) δ 8.44 (s, 1H), 8.40 (s, 1H), 7.99 (s, 1H), 4.91 (d, *J* = 5.4 Hz, 2H).

#### 1-(bromomethyl)-3-nitro-5-(trifluoromethyl)benzene (int-4)

Int-3 (5 g, 22.6 mmol) was placed in a 100 mL single-neck flask and dissolved in 40 mL of dichloromethane. Carbon tetrabromide (8.4 g, 25 mmol) was added. Then, triphenylphosphine (6.3 g, 24.0 mmol) was dissolved in 20 mL of dichloromethane and added dropwise to the above system. After the addition was complete, the mixture was stirred at room temperature overnight. Upon completion of the reaction as monitored by TLC, the reaction solution was washed once with water, and the organic phase was washed once with saturated aqueous sodium chloride solution. The organic layer was dried over anhydrous sodium sulfate, concentrated by rotary evaporation, and purified by column chromatography to yield 5.82 g of a pale yellow oil (91.0% yield). ^1^H NMR (500 MHz, CDCl_3_) δ 8.47 (s, 1H), 8.44 (s, 1H), 7.99 (s, 1H), 4.58 (s, 2H).

#### 1-isopropyl-4-(3-nitro-5-(trifluoromethyl)benzyl)piperazin-2-one (int-5)

Int-4 (4.9 g, 17.24 mmol) and int-2 (2.45 g, 17.24 mmol) were placed in a 100 mL single-neck flask and dissolved in 30 mL of tetrahydrofuran. Triethylamine (5 mL, 34.48 mmol) was added dropwise, and the mixture was reacted at room temperature for 12 hours. Upon completion of the reaction as monitored by TLC, silica gel was added, the solvent was removed by rotary evaporation, and the residue was purified by column chromatography to yield 5.08 g of a pale yellow solid (85.4% yield). ^1^H NMR (500 MHz, CDCl_3_) δ 8.41 (dt, *J* = 7.2, 2.0 Hz, 2H), 7.94 (s, 1H), 4.87 (hept, *J* = 6.9 Hz, 1H), 3.70 (s, 2H), 3.28 – 3.23 (m, 2H), 3.17 (s, 2H), 2.74 – 2.68 (m, 2H), 1.14 (d, *J* = 6.8 Hz, 6H).

#### 4-(3-amino-5-(trifluoromethyl)benzyl)-1-isopropylpiperazin-2-one (int-6)

Int-5 (7.1 g, 20.37 mmol) was placed in a 250 mL single-neck flask and dissolved in 50 mL of N,N-dimethylformamide. 4,4’-Bipyridine (160 mg, 1.03 mmol) was added, and the reaction solution was cooled in an ice-water bath. Tetrahydroxydiboron (9.2 g, 102.86 mmol) was slowly added in portions, and then the mixture was slowly warmed to room temperature. Upon completion of the reaction as monitored by TLC, the reaction mixture was diluted with ethyl acetate and washed twice with water, twice with saturated aqueous sodium bicarbonate solution, and twice with saturated aqueous sodium chloride solution. The organic layer was dried over anhydrous sodium sulfate, and the solvent was removed by rotary evaporation to yield 6.4 g of a pale yellow solid (98.9% yield). ^1^H NMR (500 MHz, CDCl_3_) δ 6.92 (s, 1H), 6.80 (s, 2H), 4.85 (hept, *J* = 6.8 Hz, 1H), 3.87 (s, 2H), 3.46 (s, 2H), 3.22 – 3.19 (m, 2H), 3.14 (s, 2H), 2.66 – 2.61 (m, 2H), 1.12 (d, *J* = 6.8 Hz, 6H).

#### methyl 3-amino-4-ethylbenzoate (int-7)

3-amino-4-ethylbenzoic acid (5 g, 30.3 mmol) was placed in a 250 mL single-neck flask and dissolved in 100 mL of methanol. Thionyl chloride (2.5 mL, 33.33 mmol) was added dropwise, and the mixture was heated to 80 °C under reflux overnight. Upon completion of the reaction as monitored by TLC, the mixture was cooled to room temperature and neutralized with 7 M ammonia in methanol solution. The solvent was removed by rotary evaporation, and the resulting solid residue was dissolved in dichloromethane. The solution was washed once with water and three times with saturated aqueous sodium chloride solution. The organic phase was dried over anhydrous sodium sulfate, and the solvent was removed by rotary evaporation to yield 5.4 g of a pale yellow solid (100% yield). ^1^H NMR (500 MHz, CDCl_3_) δ 7.42 (dd, *J* = 7.8, 1.7 Hz, 1H), 7.35 (d, *J* = 1.7 Hz, 1H), 7.13 (d, *J* = 7.8 Hz, 1H), 3.88 (s, 3H), 3.74 (s, 2H), 2.55 (q, *J* = 7.5 Hz, 2H), 1.27 (t, *J* = 7.6 Hz, 3H).

#### methyl 4-ethyl-3-iodobenzoate (int-8)

Int-7 (5.4 g, 30.3 mmol) was placed in a 250 mL single-neck flask and dissolved in 5 mL of tetrahydrofuran and 50 mL of water. The solution was cooled in an ice-water bath, and 5 mL of concentrated sulfuric acid was added dropwise. Then, sodium nitrite (3.1 g, 45.45 mmol) was dissolved in 20 mL of water and added dropwise to the above system, and the reaction was maintained in the ice bath for 2 hours. Subsequently, potassium iodide (7.5 g, 45.45 mmol) was dissolved in 20 mL of water and added dropwise to the above system under the ice bath. After the addition was complete, the mixture was slowly warmed to room temperature. After 5 hours, the reaction was monitored as complete, and saturated aqueous sodium thiosulfate solution was added dropwise to quench the reaction. The aqueous phase was extracted twice with dichloromethane, and the organic phases were combined and washed twice with saturated aqueous sodium chloride solution. The organic layer was dried over anhydrous sodium sulfate, concentrated by rotary evaporation, and purified by column chromatography to yield 7.6 g of a colorless oil (86.5% yield). ^1^H NMR (400 MHz, CDCl_3_) δ 8.47 (d, *J* = 1.8 Hz, 1H), 7.94 (dd, *J* = 7.9, 1.8 Hz, 1H), 7.28 (d, *J* = 8.2 Hz, 1H), 3.90 (s, 3H), 2.77 (q, *J* = 7.5 Hz, 2H), 1.22 (t, *J* = 7.5 Hz, 3H).

#### methyl 4-ethyl-3-ethynylbenzoate (int-9)

Int-8 (7.5 g, 25.86 mmol), tetrakis(triphenylphosphine)palladium (3 g, 2.6 mmol), and copper(I) iodide (500 mg, 2.6 mmol) were placed in a 250 mL single-neck flask. The system was purged with argon three times, and 50 mL of anhydrous acetonitrile was added to dissolve the mixture. Then, trimethylsilylacetylene (18 mL, 130 mmol) and anhydrous triethylamine (10 mL, 78 mmol) were added separately, and the mixture was heated to 60 °C and reacted overnight. Upon completion of the reaction, the mixture was cooled to room temperature, and the reaction solution was filtered through Celite under vacuum. The filtrate was concentrated by rotary evaporation to give a black solid. To this black solid, 50 mL of methanol was added to dissolve it, followed by the addition of potassium carbonate (11 g, 78 mmol), and the mixture was reacted at room temperature for 30 minutes. Upon completion of the reaction as monitored by TLC, the residual solid was removed by vacuum filtration. The filtrate was concentrated by rotary evaporation and purified by column chromatography to yield 4.2 g of a brown oil (86.4% total yield over two steps). ^1^H NMR (500 MHz, CDCl_3_) δ 8.14 (d, *J* = 1.8 Hz, 1H), 7.94 (dd, *J* = 8.1, 1.8 Hz, 1H), 7.30 (d, *J* = 8.0 Hz, 1H), 3.91 (s, 3H), 3.29 (s, 1H), 2.88 (q, *J* = 7.6 Hz, 2H), 1.27 (t, *J* = 7.6 Hz, 3H).

#### methyl 4-ethyl-3-(pyrazolo[1,5-a]pyrimidin-6-ylethynyl)benzoate (int-10)

Int-9 (570 mg, 3 mmol), 3-bromopyrazolo[1,5-a]pyrimidine (650 mg, 3.3 mmol), tetrakis(triphenylphosphine)palladium (347 mg, 0.3 mmol), and copper(I) iodide (57 mg, 0.3 mmol) were placed in a 50 mL single-neck flask. The system was purged with argon three times, and 10 mL of anhydrous N,N-dimethylformamide was added to dissolve the mixture. Anhydrous triethylamine (1 mL, 6 mmol) was then added, and the mixture was heated to 80 °C and reacted overnight. Upon completion of the reaction as monitored by TLC, the mixture was cooled to room temperature and filtered through Celite under vacuum. The filtrate was concentrated by rotary evaporation, and the residue was purified by column chromatography to yield 742 mg of a pale yellow solid (81.1% yield). ^1^H NMR (500 MHz, CDCl_3_) δ 8.86 (dd, *J* = 2.1, 0.9 Hz, 1H), 8.58 (d, *J* = 2.1 Hz, 1H), 8.22 (d, *J* = 1.9 Hz, 1H), 8.19 (d, *J* = 2.3 Hz, 1H), 7.99 (dd, *J* = 8.1, 1.8 Hz, 1H), 7.37 (dd, *J* = 8.1, 0.6 Hz, 1H), 6.76 (dd, *J* = 2.3, 0.9 Hz, 1H), 3.94 (s, 3H), 2.95 (q, *J* = 7.6 Hz, 2H), 1.34 (t, *J* = 7.6 Hz, 3H).

#### 4-ethyl-3-(pyrazolo[1,5-a]pyrimidin-6-ylethynyl)benzoic acid (int-11)

Int-10 (740 mg, 2.4 mmol) was placed in a 50 mL single-neck flask and dissolved in 10 mL of tetrahydrofuran and 10 mL of methanol. Sodium hydroxide (200 mg, 4.8 mmol) was dissolved in 10 mL of water and added dropwise to the above mixture. The mixture was heated to 50 °C and reacted for 1 hour. Upon completion of the reaction as monitored by TLC, the mixture was cooled to room temperature, and 37% concentrated aqueous hydrochloric acid was added to adjust the pH of the solution to 1–2. The resulting precipitate was collected by vacuum filtration, and the filter cake was washed with water and dried in an oven to yield 600 mg of a white solid (85.9% yield). ^1^H NMR (500 MHz, DMSO-*d*_6_) δ 13.04 (s, 1H), 9.59 (d, *J* = 2.0 Hz, 1H), 8.71 (d, *J* = 2.0 Hz, 1H), 8.34 (d, *J* = 2.3 Hz, 1H), 8.10 (d, *J* = 1.8 Hz, 1H), 7.93 (dd, *J* = 8.1, 1.8 Hz, 1H), 7.50 (d, *J* = 8.0 Hz, 1H), 6.84 (d, *J* = 2.3 Hz, 1H), 2.94 (q, *J* = 7.5 Hz, 2H), 1.27 (t, *J* = 7.5 Hz, 3H).

#### 4-ethyl-*N*-(3-((4-isopropyl-3-oxopiperazin-1-yl)methyl)-5-(trifluoromethyl)phenyl)-3-(pyrazolo[1,5-a]pyrimidin-6-ylethynyl)benzamide (YLJ-4-49)

Int-11 (50 mg, 0.172 mmol), int-6 (36 mg, 0.115 mmol), and HATU (65 mg, 0.172 mmol) were placed in a 25 mL single-neck flask. The system was purged with argon three times, and 2 mL of anhydrous *N*,*N*-dimethylformamide was added to dissolve the mixture. DIPEA (40 μL, 0.230 mmol) was then added, and the mixture was heated to 80 °C for reaction. After 4 hours, the reaction was monitored as complete by TLC, and heating was stopped. The reaction solution was poured into 100 mL of water and extracted with ethyl acetate three times. The organic phases were combined and washed three times with saturated aqueous sodium chloride solution. The organic layer was dried over anhydrous sodium sulfate, and the solvent was removed by rotary evaporation. The residue was purified by column chromatography to yield 40 mg of a pale yellow solid (59.1% yield). ^1^H NMR (600 MHz, CDCl_3_) δ 8.85 (d, *J* = 2.1 Hz, 1H), 8.57 (d, *J* = 2.0 Hz, 1H), 8.33 – 8.28 (m, 1H), 8.19 (d, *J* = 2.3 Hz, 1H), 8.07 (d, *J* = 1.9 Hz, 1H), 7.91 (d, *J* = 23.1 Hz, 2H), 7.87 (dd, *J* = 8.1, 2.0 Hz, 1H), 7.41 (d, *J* = 8.0 Hz, 1H), 7.37 (s, 1H), 6.76 (d, *J* = 2.3 Hz, 1H), 4.85 (hept, *J* = 6.8 Hz, 1H), 3.62 (s, 2H), 3.25 (t, *J* = 5.4 Hz, 2H), 3.18 (s, 2H), 2.96 (q, *J* = 7.6 Hz, 2H), 2.71 (d, *J* = 5.5 Hz, 2H), 1.35 (t, *J* = 7.6 Hz, 3H), 1.12 (d, *J* = 6.8 Hz, 6H). ^13^C NMR (151 MHz, CDCl_3_) δ 164.81, 163.86, 149.77, 149.62, 146.07, 145.28, 137.73, 135.82, 131.14, 130.65 (q, *J* = 32.6 Hz), 129.89, 127.77, 126.99, 122.72 (q, *J* = 272.7 Hz), 122.60, 120.98, 120.46, 115.31, 115.28, 104.65, 97.04, 90.03, 85.70, 60.23, 56.35, 48.56, 42.63, 38.58, 26.82, 18.08, 13.47. ^19^F NMR (376 MHz, CDCl_3_) δ -62.55. HRMS (ESI) for C_32_H_32_F_3_N_6_O_2_ [M + H]^+^, calcd: 589.2533, found: 589.2540. HPLC purity: 95.24% (t_R_ = 12.41 min).

### Statistical analysis

Statistical analyses were performed using GraphPad Prism (version 10). Each data point represented an independent sample. Data are presented as mean ± standard deviation (SD) or mean ± standard error of the mean (SEM), as indicated in the corresponding figure legends. Statistical significance was defined as *p* < 0.05. Exact *p* values or non-significance labels are shown for the comparisons indicated in the figures.

## Data availability

Raw data from the HiBiT-based screening and kinase profiling assays are provided in the manuscript and its **Supplementary Information**.

## Acknowledgements

We thank the technological support from the core facilities in Shanghai Institute of Organic Chemistry, Chinese Academy of Sciences. We also thank Xiaoju Wang, Ashley Wolfe, Matthew Goodrich, Christine Caldwell-Smith, Amanda Miller, Yitong Yin, Melissa Dunn, and Parker Schanen at the Michigan Center for Translational Pathology, University of Michigan, for their assistance and support. This work was supported by the Strategic Priority Research Program of the Chinese Academy of Sciences (XDB1060000 to K.D.) and the National Natural Science Foundation of China (22521104 to K.D.). A.M.C. is a Howard Hughes Medical Institute Investigator, an A. Alfred Taubman Scholar, and an American Cancer Society Professor.

## Supplementary figure legends

**Figure S1.**
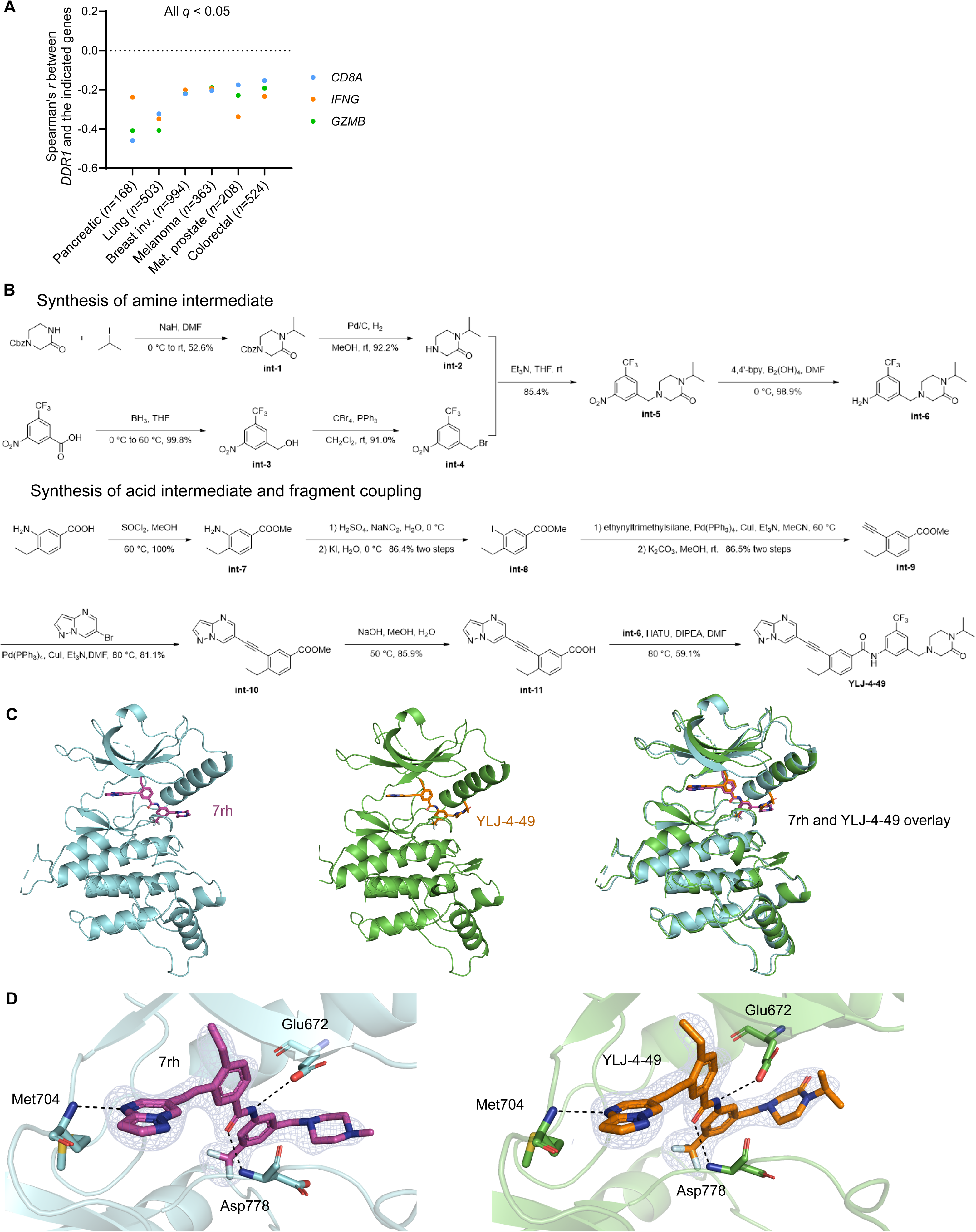
Synthesis of YLJ-4-49 and its binding interactions with the DDR1 kinase domain. **(A)** Spearman correlations between *DDR1* expression and *CD8A*, *IFNG*, or *GZMB* expression in the indicated pancreatic, lung, invasive breast, melanoma, metastatic prostate, and colorectal cancer datasets. All datasets were obtained from The Cancer Genome Atlas (TCGA), except for the metastatic prostate cancer dataset, which was obtained from the SU2C-PCF (Stand Up to Cancer/Prostate Cancer Foundation) 2019 cohort [42]. Inv.: invasive; Met.: metastatic. **(B)** Synthetic route of YLJ-4-49. **(C)** Crystal structures of the DDR1 kinase domain bound to 7rh (left) and YLJ-4-49 (middle), with the DDR1 kinase domains shown as cyan and green cartoons and the corresponding ligands depicted as purple and orange sticks, respectively. Right, structural superposition of the DDR1–7rh and DDR1–YLJ-4-49 complexes, highlighting the similar overall conformations and ligand-binding orientations. **(D)** Electron density maps of 7rh and YLJ-4-49 in DDR1. Close-up views of the DDR1 binding sites containing 7rh (left) and YLJ-4-49 (right). DDR1 is shown as cyan and green cartoons, respectively, with key interacting residues represented as sticks. 7rh and YLJ-4-49 are shown as purple and orange sticks, respectively. Hydrogen bonds are indicated by black dashed lines. The 2Fo–Fc electron density maps are shown as light blue meshes contoured at 1.0σ.

**Figure S2.**
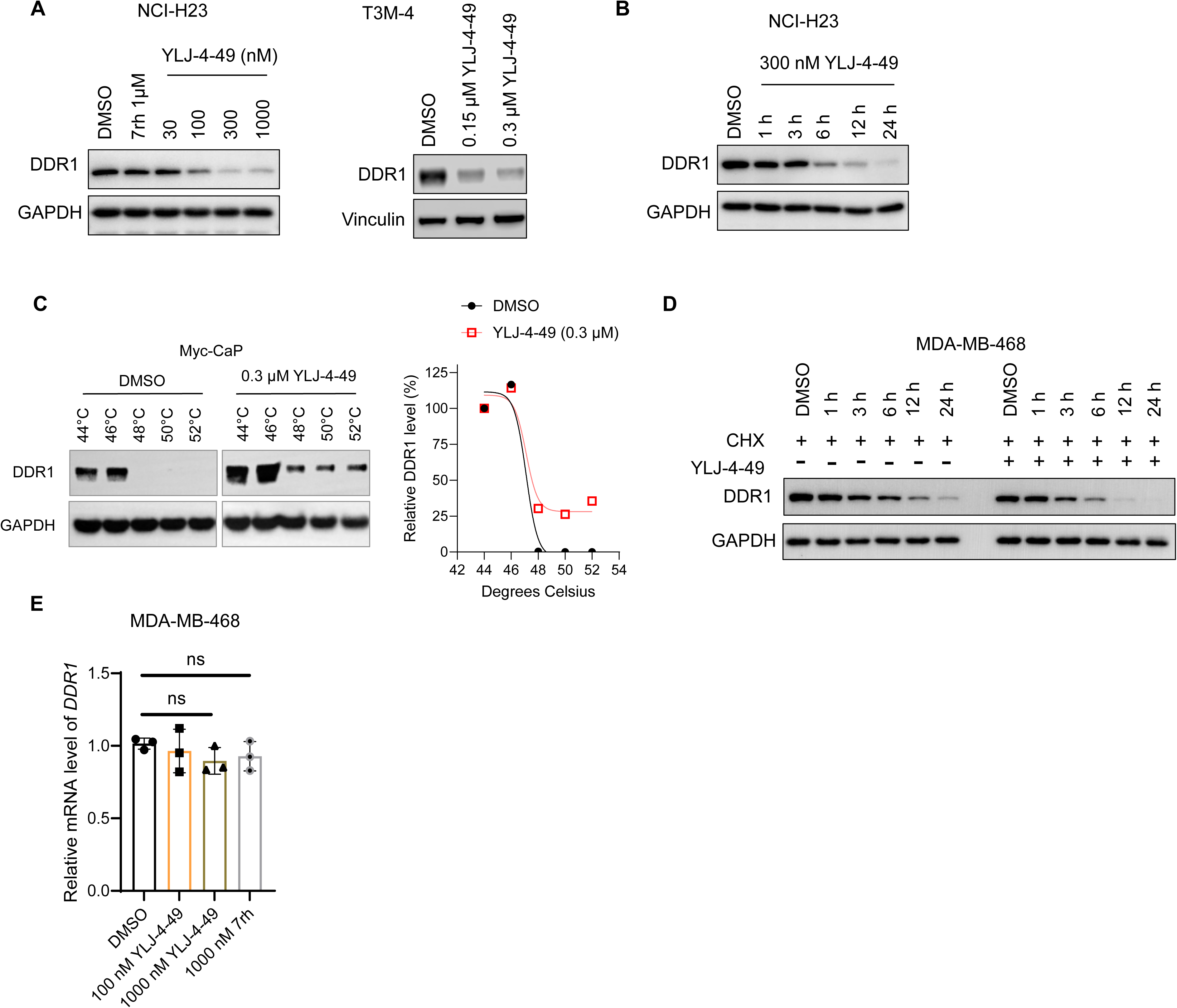
Additional characterization of YLJ-4-49-induced post-transcriptional DDR1 depletion. **(A)** Immunoblot analysis of the indicated proteins in NCI-H23 and T3M-4 cells treated with YLJ-4-49 at the indicated concentrations for 16 hours. **(B)** Time-course immunoblot analysis of NCI-H23 cells treated with 300 nM YLJ-4-49 for the indicated durations. **(C)** Cellular thermal shift assay in Myc-CaP cells treated with DMSO or 0.3 μM YLJ-4-49. Immunoblots and relative DDR1 abundance are shown across the indicated temperatures. **(D)** Cycloheximide (CHX)–chase analysis of DDR1 protein stability in MDA-MB-468 cells treated with CHX (100 µg/mL) in the presence or absence of YLJ-4-49 (300 nM) for the indicated durations. **(E)** Relative *DDR1* mRNA abundance in MDA-MB-468 cells treated with DMSO, 100 or 1,000 nM YLJ-4-49, or 1,000 nM 7rh, for 16 hours. Data were acquired with technical triplicates and presented as mean ± SD. Statistical significance was determined using unpaired Student’s t-tests with Bonferroni’s correction for multiple comparisons. ns, not significant.

**Figure S3.**
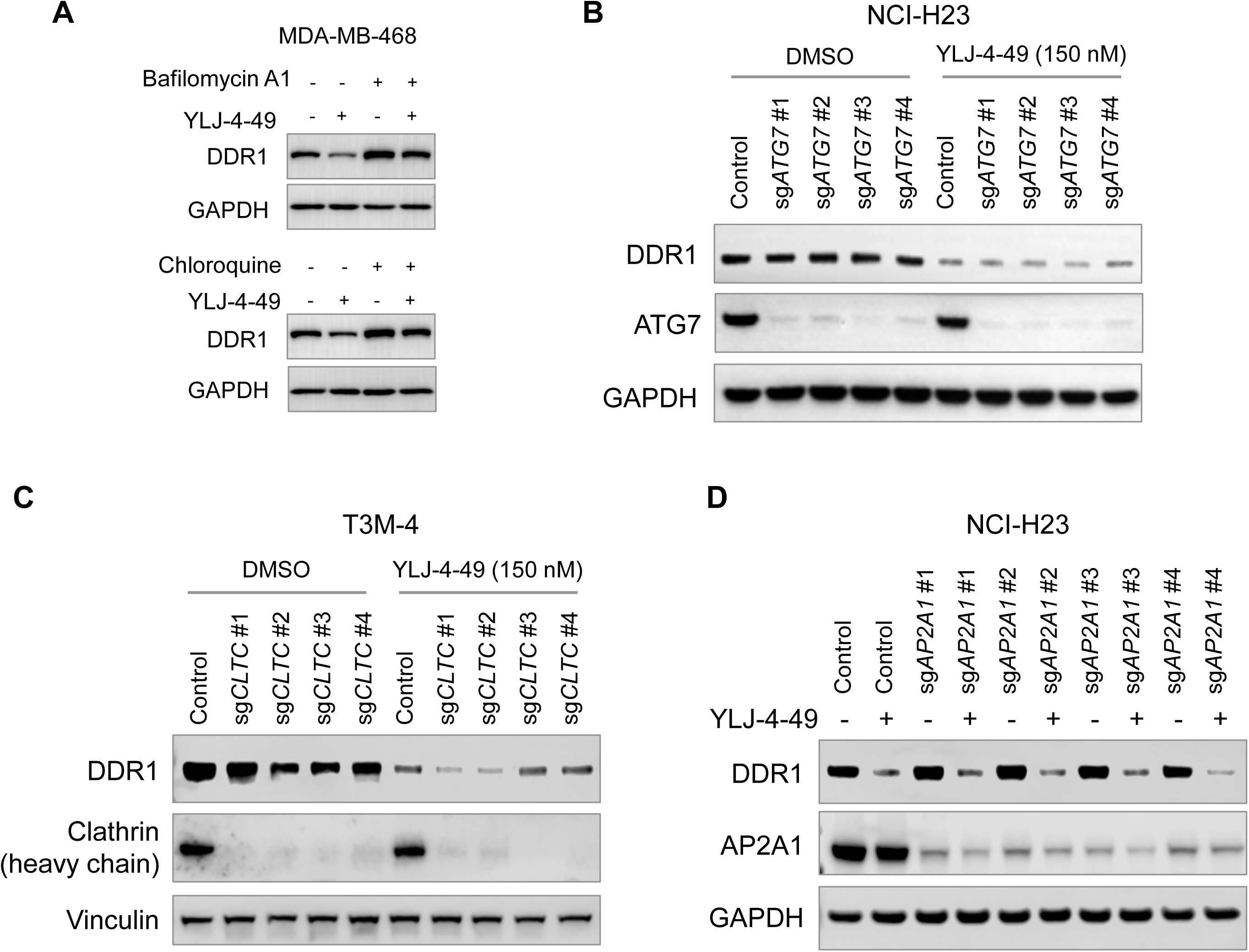
Additional pharmacological and genetic analyses of the DDR1 degradation pathway. **(A)** Immunoblot analysis of DDR1 in MDA-MB-468 cells treated with 150 nM YLJ-4-49 with or without 100 nM bafilomycin A1 or 15 µM chloroquine. Cells were pretreated with the indicated autophagy inhibitors for 3 hours, followed by the addition of YLJ-4-49 for a further 16 hours. **(B)** Immunoblot analysis of the indicated proteins in control NCI-H23 cells or cells expressing four independent *ATG7*-targeting sgRNAs, after DMSO or 150 nM YLJ-4-49 treatment for 16 hours. **(C)** Immunoblot analysis of clathrin heavy chain and DDR1 in control T3M-4 cells or cells expressing four independent *CLTC*-targeting sgRNAs, after DMSO or 150 nM YLJ-4-49 treatment for 16 hours. **(D)** Immunoblot analysis of AP2A1 and DDR1 in control NCI-H23 cells or cells expressing four independent *AP2A1*-targeting sgRNAs, with or without 150 nM YLJ-4-49 treatment for 16 hours. GAPDH or vinculin is shown as the loading control.

**Figure S4.**
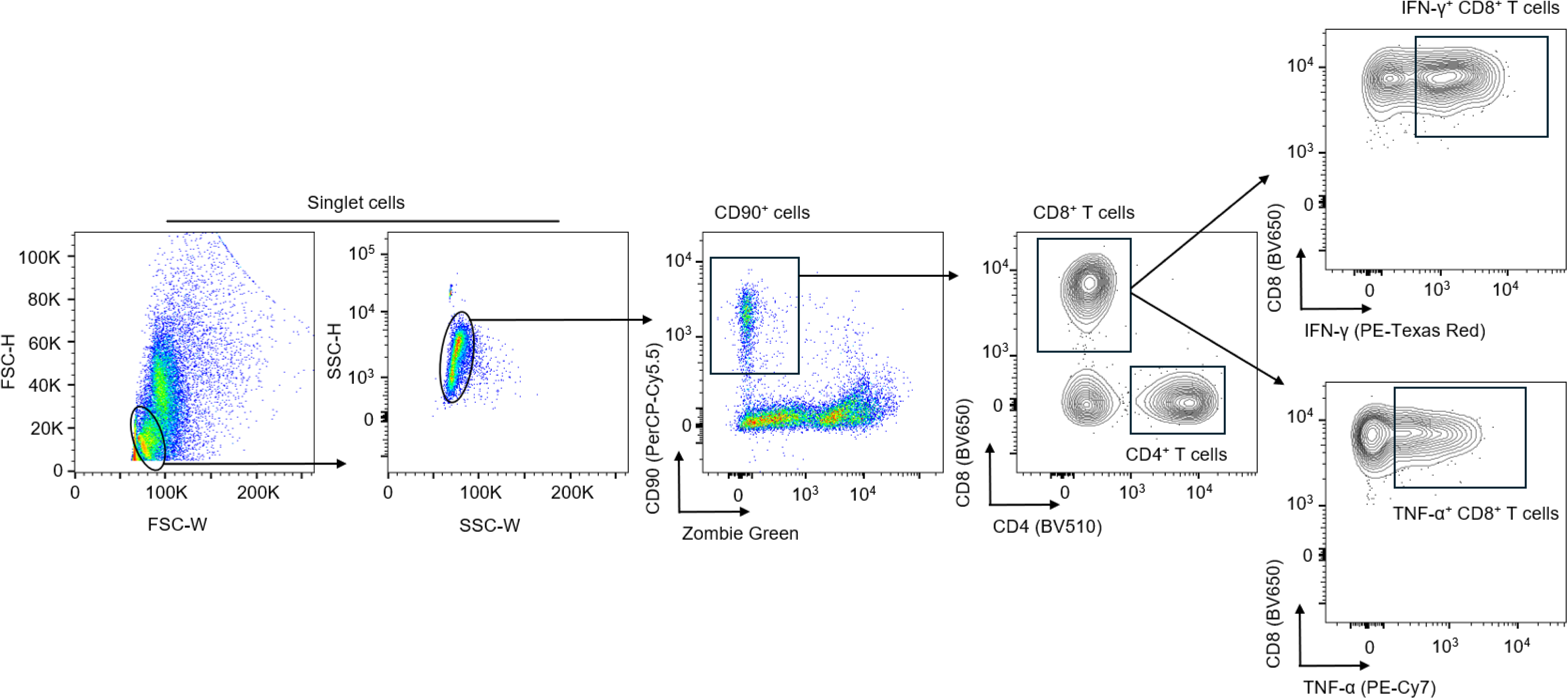
Flow cytometric gating strategy for endogenous tumor-infiltrating T cells. Representative gating strategy for the TRAMP-C2 tumor analyses in Fig. 4G. Singlets were selected using FSC-H versus FSC-W and SSC-H versus SSC-W, followed by viable Zombie Green-negative, CD90-positive cells. CD8-positive and CD4-positive T cell populations were identified, and IFN-γ-positive or TNF-α-positive populations were gated within CD8-positive T cells. Fluorophores are specified on the axes.

**Figure S5.**
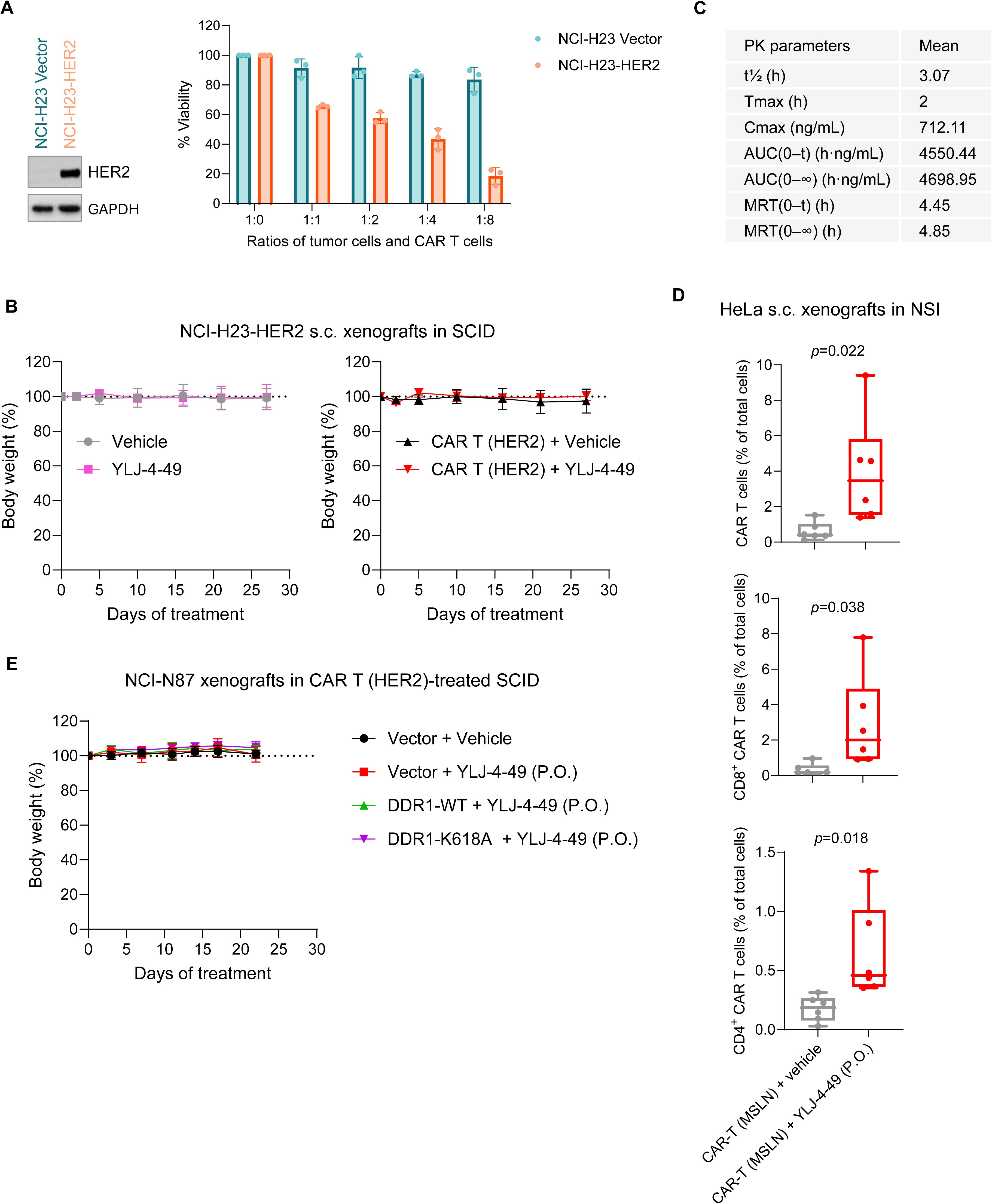
Supporting characterization of CAR T cell models, oral pharmacokinetics, and intratumoral CAR T cell abundance. **(A)** Immunoblot validation (left) of HER2 expression in engineered NCI-H23 cells and viability (right) of vector-expressing or HER2-expressing NCI-H23 cells co-cultured with HER2-directed CAR T cells at the indicated tumor-cell:effector-T cell ratios. Data were acquired with technical triplicates and presented as mean ± SD. **(B)** Relative body weight of SCID mice bearing NCI-H23-HER2 xenografts and receiving vehicle or YLJ-4-49 (20 mg/kg, intraperitoneally, every other day) without CAR T cells (left) or with HER2-directed CAR T cells (right), over the displayed monitoring interval. **(C)** Mean pharmacokinetic parameters for YLJ-4-49 following oral (P.O.) administration at 7 mg/kg in rats. *n* = 3 rats per group. t½, half-life; Tmax, time to maximum plasma concentration; Cmax, maximum plasma concentration; AUC, area under the concentration–time curve; MRT, mean residence time. **(D)** Quantification of intratumoral CAR T, CD8⁺ CAR T, and CD4⁺ CAR T cells, expressed as a percentage of total cells, in HeLa xenografts from SCID mice treated as described in Fig. 5D. Data are presented as box-and-whisker plots. Statistical significance was determined using unpaired Student’s t-tests. **(E)** Relative body weight of SCID mice bearing the indicated NCI-N87 xenografts and receiving the treatments described in Fig. 5E.

## Supplementary Tables (Excel files)

**Table S1.** Sequences of sgRNAs used in this study.

**Table S2.** DDR1 degradation efficacy of compounds evaluated in the HiBiT-based screening.

**Table S3.** Chemical structures of compounds included in the HiBiT-based screening.

**Table S4.** Kinase profiling of YLJ-4-49 against a panel of 340 kinases.

